# A synthetic feedforward circuit enhances the spatially-regulated drought-induced suberin barrier in the rice root system

**DOI:** 10.64898/2026.12.20.775374

**Authors:** Alexander T. Borowsky, Syed Adeel Zafar, Earl K. Givens, Ethan Loc Nguyen, Anil Bhatia, Varun Kumaravelu, Axel Busch Castro, Matthew Chow, Si Nian Char, Zhengzhi Zhang, Bo Liu, Alex Cantó-Pastor, Bing Yang, Siobhan M. Brady, Julia Bailey-Serres

## Abstract

Drought limits crop yields, but plant roots adjust to changes in water availability in part by deposition of suberin, a hydrophobic heteropolymer, in the specialized endodermis and exodermis cell layers to serve as an intercellular barrier. However, soil dries unevenly. Shallow soil dries first while deeper layers stay moist, and thus shallow and deeper parts of the root system experience different environments. While many root cell type responses to drought stress are known, these studies have yet to evaluate how these responses vary across a heterogeneous soil environment. Here we combine whole-root-system imaging, depth-resolved transcriptomics and modulation of local soil water potential to define spatial dynamics and genetic control of root suberization under drought. We show that suberization is defined by local water availability and root developmental stage, with shallow roots showing earlier and stronger suberin deposition and abscisic acid responsive gene activation than deep roots. Loss-of-function mutations in the enzyme *ALIPHATIC SUBERIN FERULOYL TRANSFERASE* or transcription factor *MYB92a* reduces drought-induced suberization of both barrier layers. To accelerate suberin deposition towards younger (apical) regions of deep roots, we built a synthetic feedforward circuit that increases drought-responsive suberin biosynthesis and deposition. In a soil drydown experiment, suberin-deficient mutants show a decline in photosynthetic efficiency earlier than wild type, whereas feedforward lines maintain efficiency for longer than wild type. These findings demonstrate that rice root suberization is locally tuned and conditionally engineered root barriers is a promising strategy to engineer drought-resilient crops.

**Significance Statement:** Rice feeds more than half of the world’s population and requires more water to grow than any other food crop. Climate variability in rainfed agriculture and water-saving irrigation practices can expose roots to yield-limiting drought. As soil dries, roots deposit suberin, a waxy polymer, in walls of specialized cell types to restrict water loss. We show that suberin deposition varies across the root system developmentally and according to local water availability. Using a synthetic genetic circuit, we engineered rice lines that accelerate suberin biosynthesis and deposition and maintain photosynthetic efficiency longer under prolonged drought. This study reveals how rice adjusts root barriers under changing environments and provides a strategy to engineer drought-responsive barriers to adapt crops to water-saving irrigation practices and climate variability.

## Introduction

Drought stress due to varying climatic conditions threaten and regularly suppress crop yields (1). Improving tolerance to periods of moderate water deficit could bolster yields in the face of climate change (2). One limitation to widespread adoption of the water use and methane emission reducing practice of alternate wetting and drying of fields is the risk of yield losses, particularly if the drydown persists and soil water potential drops below an acceptable threshold (3). Roots are the plant’s primary interface with water and nutrient availability. Rice genotypes that escape dry regions of soil by elongating roots towards moisture are effective in improving tolerance to periods of reduced water availability during vegetative and reproductive growth stages (4, 5). There are other traits that are important for soil water deficit tolerance across angiosperm species that impact specific cell layers of the root system, including the formation of an apoplastic (cell wall) barrier of comprised of lamellae of suberin, a waxy heteropolymer which helps the plant to maintain water status in aerial organs (6, 7).

Our previous work to understand cell type responses to water deficit in rice involved collecting whole root systems, therefore not considering variation associated with root depth (8), however, such variation is expected. For example, young shallow crown (nodal) roots of grasses become arrested when plants are under water deficit (9), whereas deeper roots pioneer downwards towards moisture (10). Although shallow root systems develop in paddies, genotypes capable of constitutively deeper roots are characteristic of upland irrigated rice. Deep rooting is mediated by the gene *DEEPER ROOTING 1* (*OsDRO1*) and its homolog, *quantitative trait locus for SOIL SURFACE ROOTING 1* (*qSRO1),* which enables water deficit avoidance by allowing roots to access water reserves deep in the soil (4). This gradient can be recapitulated in pot experiments where water is withheld (drydown), with the shallower zone losing moisture sooner than the deeper zone.

Soil moisture gradients contribute to the whole-plant response to stress but also to the spatial responses of shallow and deeper roots. The soil water potential differential to the plant’s water status determines the direction and rate at which water moves through the soil-plant-atmosphere continuum (11). Mechanistically, this can influence response signaling, as demonstrated in *Arabidopsis thaliana* (Arabidopsis) by the diffusion of ABA from the phloem when the flux of water is from the root to the soil, repressing root branching, termed xerobranching (12). In maize, rice, and Arabidopsis, ethylene accumulation on the air side or roots in soil represses lateral root emergence, termed hydropatterning (9, 13). Cell physiological changes that occur during the growth of roots also contribute to water potential variation within the organ, which allows for biophysical detection of moisture gradients in the soil, which leads to patterning of lateral root formation, preferentially towards areas of water availability (9). This sophisticated developmental control is necessary for plants to thrive in local microenvironments with uneven distribution of water, particularly important when water is limited.

In addition to changes in root system architecture, plants adapt to water deficit by inducing suberized apoplastic barriers in specialized cell layers (14). Suberin (15) is deposited in the endodermis cell wall, and in the exodermis in some species including rice. Lignified barriers, phenolic polymers without an aliphatic component, also exist in these cell layers, including the endodermal casparian strip and varied exodermal modifications (14). These barriers can be environmentally plastic (16), and particularly the exodermis exhibits varied responses across species (17). Suberin deposition is regulated by ABA in rice in compacted soil (18) and stagnant flooding (19, 20) and by drought in other species (6, 7). Mutation of the transporter *REDUCED CULM NUMBER1*, which exports suberin monomers to the apoplast, causes reduced tolerance to stagnant flooding (21), and mutations of regulatory MYB transcription factors required for endodermal cell suberization reduce tolerance to salt stress (22).

Given the spatial heterogeneity in the root environment, it is critical to understand how these key cell type-specific responses to water deficit vary across the root system. To do so, we conducted a time course water-deficit experiment in a controlled greenhouse. We profiled the temporal changes in substrate water potential, shallow and deep root transcriptomes, and suberin barrier formation using whole-mount imaging of root systems. We observed that water deficit-induced suberization was most intense in the shallowest part of the root system, with suberization extending proximal to the tip in the shortest roots, whereas suberization of deeper roots was delayed. The pace of this response correlated with the intensity of the canonical ABA-responsive gene signature, suggesting that local water potential directly influences root responses, more so than water availability at the whole organism level. To perturb this response, we mutated the single copy gene encoding the enzyme aliphatic suberin feruloyl transferase (ASFT) and the transcription factor MYB92a. Both mutations reduce conditional and spatial suberin deposition in the root endodermis and exodermis. Next, we used the *ASFT* promoter to drive the expression of *MYB92b* in barrier cell layers, predicted to directly regulate *ASFT* and a network of suberin genes (23)*. pASFT:MYB92b* feedforward lines display accelerated suberin deposition deeper along the root system during water deficit stress. The enhanced suberin deposition in these lines helped plants to maintain leaf water status and photosynthetic efficiency in a greenhouse evaluation of drought, highlighting the potential to manipulate root suberin for enhanced drought resilience in crops.

## Results

### Water deficit induces a spatially distinct root suberization response

To evaluate how shallow and deep roots respond differently over time to water deficit, we profiled a 9-day time course of 4-week old Nipponbare in response to drydown to the point of leaf rolling, collecting whole root systems for suberin staining, the porous ceramic particle growth substrate to measure water content, and the shallow (upper 5 cm) and remaining deep root system for RNA sequencing (Fig. 1*A*). As expected, the growth substrate dried faster in the shallow part of the pot, resulting in earlier and more extreme reduction in water potential (Fig. 1*B*). The first principal component of the transcriptome data was well correlated with the water potential of the soil region from which the roots were collected (Fig. 1*C*).

**Fig. 1.**
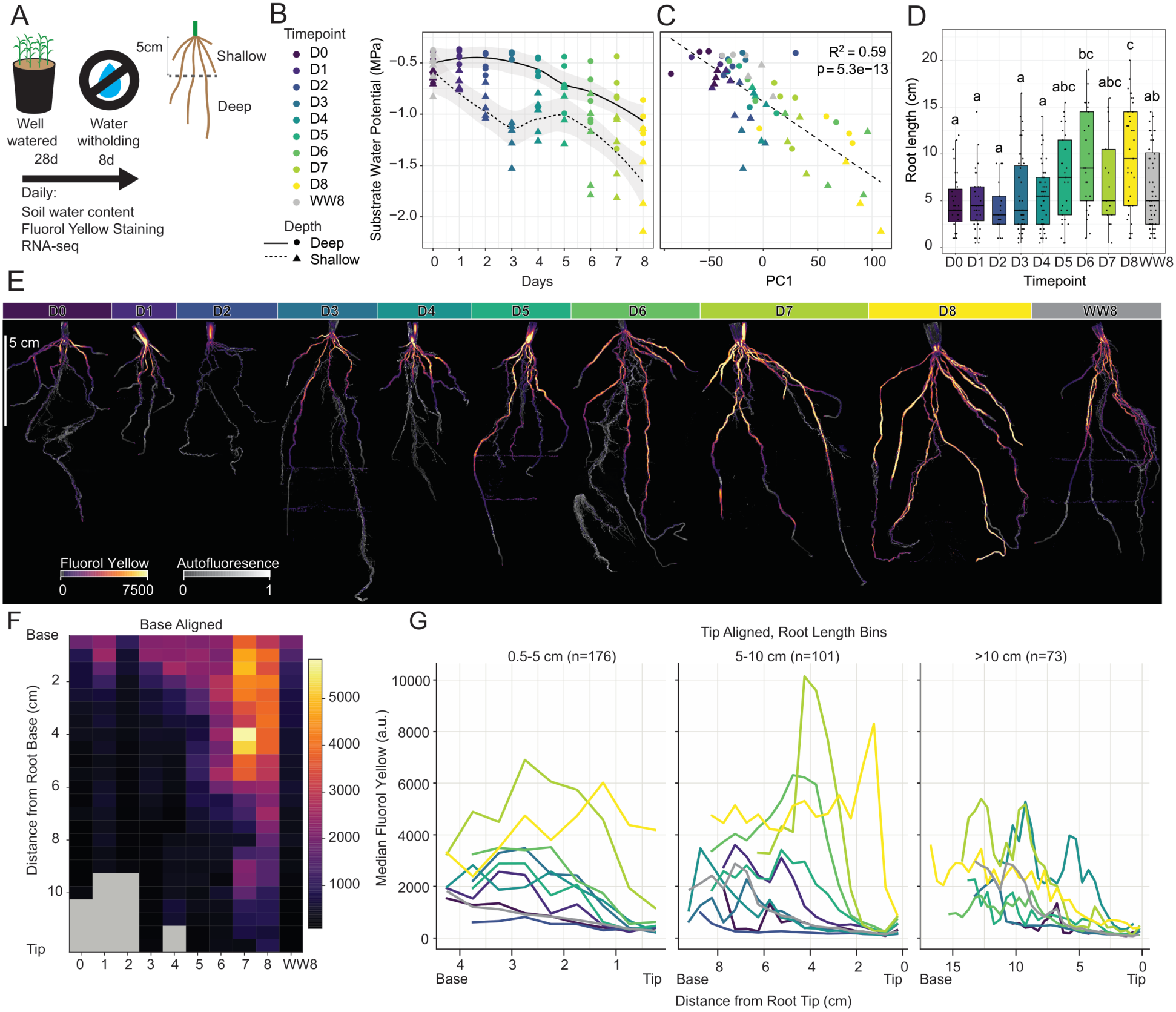
Characterization of water availability, transcriptomes and suberin deposition across root depths in a time course of water deficit stress in the greenhouse. (*A*) Experimental design. Plants were grown for 28 d then subjected to water withholding until leaf rolling (8 d; D, water deficit). Control well-watered plants were also harvested on day 8 (WW8). One whole root system per pot was collected for Fluorol Yellow staining and the upper 5 cm (shallow) and below 5 cm (deep) parts of the remaining root systems were collected for transcriptomics. Growth substrate from the corresponding part of the pot was also collected and weighed to measure water content and converted to water potential using an established calibration curve. (*B*) Substrate water potential of shallow and deep zones of the pots upon collection over time. Loess regression for shallow (dashed) and deep (solid) with 95% confidence interval shown in grey ribbon. (*C*) Correlation of the largest axis of variation in the transcriptomic data (PC1) with soil water potential. (D) Lengths of individual roots over the time course; individual roots as points, with quartile ranges shown by boxplot. (E) Representative images of whole mount staining of root systems for suberin with Fluorol Yellow (arbitrary units, a.u.) using batch-normalized autofluorescence in the Cy5 channel to visualize root anatomy where Fluorol Yellow a.u. < 300. (F) Median Fluorol Yellow profiles from root base to tip (apex) over time, across 350 roots: 17-60 roots from 2-5 plants per time point. (*G*) Tip-aligned root Fluorol Yellow profiles binned by total root length.

We wanted to understand the response of suberin at the level of the root system. To do so we performed lipophilic Fluorol Yellow 088 (FY) staining that is routinely used with Aniline Blue counterstaining to detect root suberin. For quantitative spatial visualization, we adopted the use of a Typhoon RGB biomolecular imager, a laser scanner with a large scan area that can image three-color fluorescence. This allowed simultaneous imaging of 12 or more whole root systems in the Cy2 channel to capture FY and the Cy5 channel to capture root structure from autofluorescence. A companion image analysis program called Root Analysis Tool (RAT) was developed to extract signal intensity and root length information from individual roots in these images. RAT allows for semi-automated and manual root tracing. It labels each root with a unique number, measures its length, and reports FY stain intensity along the length. This quantification shows that over the water deficit time course, root lengths increased relative to the well watered control (Fig. 1*D*). As the imaging required removal from pots, we cannot track individual roots over time. Yet, it is evident that the length increase was largely driven by the greater growth of deeper roots, and the arrest of crown root initiation and growth of shallow crown roots. This was reflected in a shifted distribution of root lengths (SI Appendix, Fig. 1*E*). The distribution of suberin across the entire root system reported by FY staining, demonstrates a progressive intensification of suberization of the root system, with the shallowest roots responding more quickly than those in the more moist deeper regions (Fig. 1*E*). This included staining all the way to the root tip of some shallow roots. FY staining progressed further into longer and deeper roots as the water deprivation was prolonged as demonstrated by quantifying the Cy2 fluorescence in 0.5 cm segments measured from the base of the plant captures the stronger suberization in the shallow 5 cm region (Fig. 1*F*). Considering roots of different lengths, when measured from tip to base, short shallow crown roots (0-5 cm long) progressively suberized to within 0.5 cm of root tip by day 8, while longer roots progressed more slowly, with suberization moving acropetally over time in roots over 5 cm (Fig. 1*G*).

To explore the molecular basis of this spatial suberization response, we considered transcript abundance patterns of gene sets that we previously defined in rice roots through cell type-specific translatome analysis using similar growth and soil drydown methods (8). First, a set of core ABA response genes, upregulated by water deficit stress independent of cell type; second, genes involved in actively dividing cells in root tips, and third genes associated with water deficit-responsive suberin induction in the root barrier layers (endodermis and exodermis). mRNAs associated with the core ABA response were up-regulated earlier and more strongly in shallow roots than deep roots (Fig. 2*A*), however, this distinction between shallow and deep roots disappeared when considering the local water potential (Fig. 2*B*). This indicates that root ABA responses in rice roots are determined by local rather than whole-plant water availability. Next, we considered if the root growth phenomenon could be explained by mRNA abundance signatures of genes associated with DNA synthesis and cell division. While dividing cell gene transcript levels decreased over the time course of the stress, they remained higher in the deep roots until the last timepoint collected (Fig. 2*C,D*). Finally, we investigated the suberin gene co-expression module we previously identified. These mRNAs were elevated in the shallower root system as compared to the deep zone, but their levels were variable within timepoints (Fig. 2*E*,*F*). Previously we required cell type-resolution translatome data to detect the upregulation of these genes by water deficit stress (8). We conclude that the suberin response at a phenotypic level is most intense in the shallowest roots earlier on in the water deficit treatment but find bulk transcriptomes have limited power to resolve the molecular response.

**Fig. 2.**
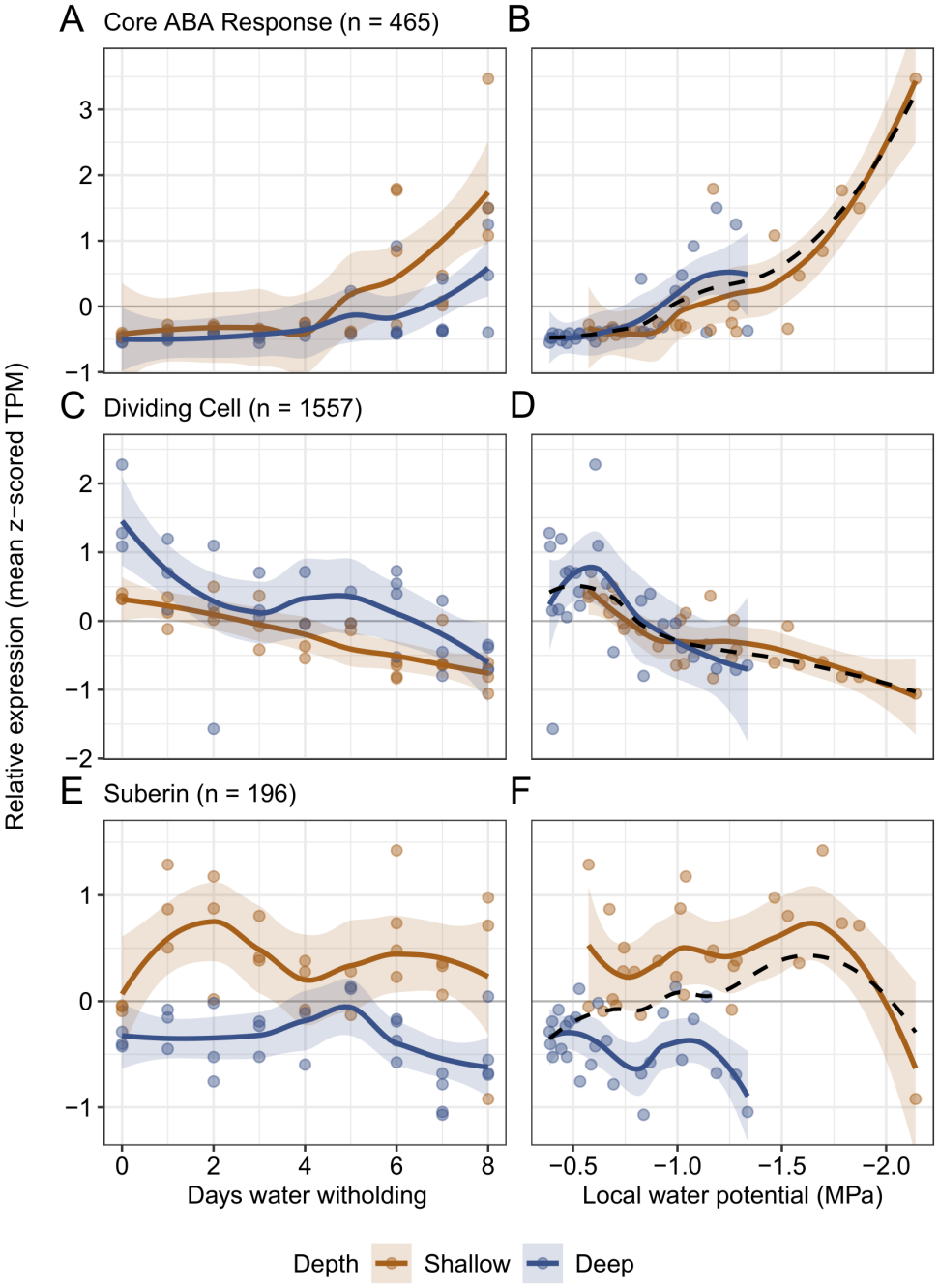
Transcriptome responses to water deficit stress according to root zone for previously identified gene sets of rice roots from (8). Core ABA Response (A,B), Dividing Cell (C,D), and Suberin (E,F), correlated with stress progression as measured by days and by water potential for different root depths. Ribbon shows 95% confidence interval for Loess regression curve fit to means of the gene levels within each replicate (dots); dashed line shows Loess regression independent of root depth.

### Genetic manipulation of root suberin barriers by genome editing

To generate genetic resources to enable us to test the function of these root barrier responses, we targeted the rice ortholog of *ALIPHATIC SUBERIN FERUYOL TRANSFERASE (ASFT)* identified in a coexpression module with other water deficit-responsive, barrier-enriched suberin genes (8). The tomato *asft* mutant has a clear defective suberin barrier phenotype, forming altered lamellae structures and having reduced tolerance to water deficit stress (24), and the orthologous fatty ω-hydroxyacid/fatty alcohol hydroxycinnamoyl transferase *FHT* in potato is required for the barrier function of the suberized potato periderm (25). There is only one *ASFT* gene encoded by the rice genome, (phylogenetically resolved in (6), providing a strong likelihood that its loss-of-function would result in a reduced suberin phenotype. This was confirmed by use of CRISPR-Cas9 to generate *asft-ko* mutants and comparing the FY staining of two independent homozygous mutants and wildtype Kitaake plants following ABA treatment on plates (*SI Appendix*, Fig. 2).

Next, we identified the MYB transcription factor in the coexpression module with the highest expression in the barrier cell translatome under water deficit stress (8), *MYB92a,* which has been shown to regulate suberin in the rice endodermis (22). To better understand the catalog of MYB transcription factors that regulate suberin in the rice barrier cells, we phylogenetically resolved the relationship between characterized suberin regulators encoded by Arabidopsis (26–30) and orthologous rice genes (Fig. 3*A*; *SI Appendix,* Fig. 3). These genes resolve into three clades; likely products of gene duplications predating the eudicot-moncot divide. Three of four members of the *MYB92* clade and two members of the *MYB39* clade members show barrier cell-enriched translatome expression under water deficit (Fig. 3*B*). *OsMYB41*, the single member of the *MYB41* clade, did not show barrier translatome enrichment, consistent with its dispensable function for suberin biosynthesis, as the double mutant *myb92a/myb41* had similar levels of suberin as the *myb92a* single mutant (22). We used CRISPR-Cas9 to generate loss-of-function mutations in *myb92a* and identified two loss-of-function alleles in Cas9 null segregants for each gene that reduced suberin by FY staining (*SI Appendix,* Fig. 2).

**Fig. 3.**
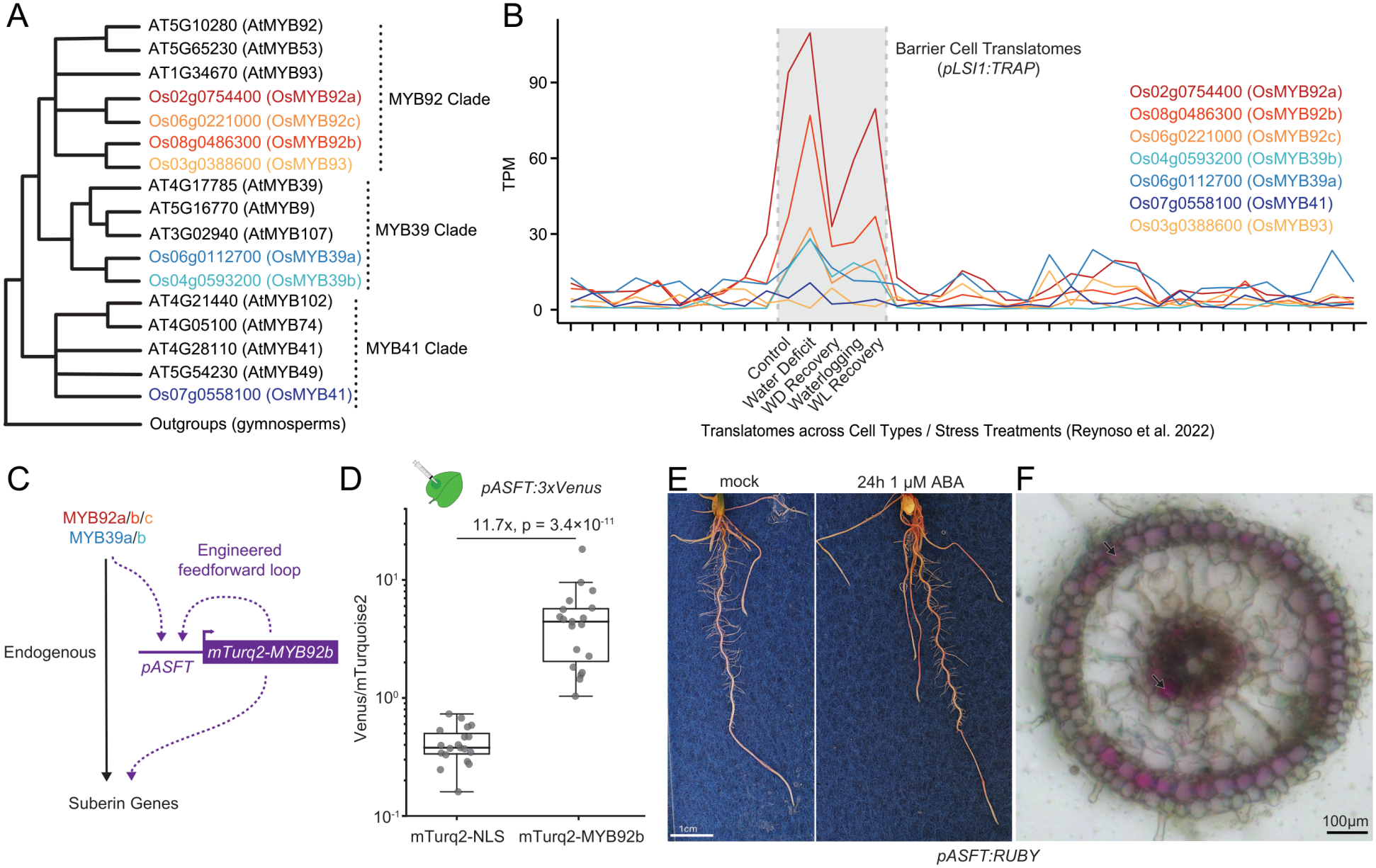
Identification of MYB transcription factors involved in barrier cell suberin in rice and design of a synthetic feedforward loop to increase suberin deposition. (*A*) Summary of phylogenetic relationships between *Arabidopsis thaliana* and *Oryza sativa* ssp. japonica *cv.* Nipponbare MYB genes, extracted from a maximum likelihood phylogeny across 29 species (SI Appendix Fig. 3). (*B*). Transcript abundance patterns of rice paralogs of Arabidopsis suberin-regulating MYBs in cell type and condition-specific translatome data (ribosome-associated mRNAs) of roots from (8). Highlighted are root barrier cell translatomes, captured using the endo- and exodermis marker line *pLSI1:TRAP* from plants cultivated under five water stress treatments (WD: water-deficit; WL: waterlogging). Unlabeled samples show levels of these mRNAs in translatomes in other cell populations. (*C*) Strategy for a synthetic feedforward loop to increase barrier suberin. (*D*) Transactivation test of the *ASFT* promoter by a *mTURQ2-MYB92b* fusion protein in *Nicotiana benthamiana* leaves. (*E*). Photograph of 7-d old *pASFT:RUBY* seedlings grown on plates and transferred to plates with 1 µM ABA or mock treated for 24 h. (*F*) Representative crown root cross section of *pASFT:RUBY* treated with 1 µM ABA for 24 h. Exodermis (outer) and endodermis (inner) labeled with arrows.

### Suberin barrier manipulation via a genetic feedforward circuit

We were interested in increasing the amount of suberin synthesized and established in spatial and conditional root barrier formation. As a first step, we designed, built and tested a synthetic feedforward circuit that might amplify native water deficit-induced suberin biosynthesis. DNA Affinity Purification and sequencing (DAP-seq) has been conducted on OsMYB92b (23), defining binding relationships in a putative gene regulatory network. The suberin coexpression module we defined (8) is enriched for DAP-seq-defined targets of OsMYB92b (89/152; 3.67x enrichment, p < 10^-33^, Fisher’s exact test). Nearly all of these (86/89) are also targets of the cross species DAP-seq for AtMYB107, a representative of the MYB39 clade (Fig. 3*A*), suggesting there is high conservation of targets across these MYB clades (*SI Appendix,* Fig. 4) (23). We hypothesized that the use of the promoter of a MYB target gene to drive the transcription of MYB92b transcription factor would faithfully accelerate the deposition of suberin along the developmental gradient (Fig. 3*C*). To achieve this, we cloned the promoter of *ASFT* (*pASFT;* 2512 bp upstream of the ATG; including the 91 bp predicted 5’ UTR and DAP-seq peak at −1555 bp) and confirmed that it could be activated by MYB92b in a reporter assay in *Nicotiana benthamaiana* leaves (Fig. 3*D*), even though this construct lacks the MYB92b DAP-seq peaks in the second intron and region downstream of the annotated polyadenylation site (*SI Appendix,* Fig. 4). Next, we tested if this *pASFT* region determined the expected patterning when used to drive the expression of the RUBY reporter (31) in rice. The betalin red pigment accumulation of roots of ABA treated seedlings demonstrates ABA-inducibility of the promoter (Fig. 3*E*). Cross sectioning of these ABA-treated roots shows pigment accumulation in the exodermal and endodermal radial cell layers (Fig. 3*F*). To build a feedforward (FF) circuit, the tested *ASFT* promoter was fused to *mTurq2-MYB92b* (*pASFT:MYB92b)* and transformed into rice.

**Fig. 4.**
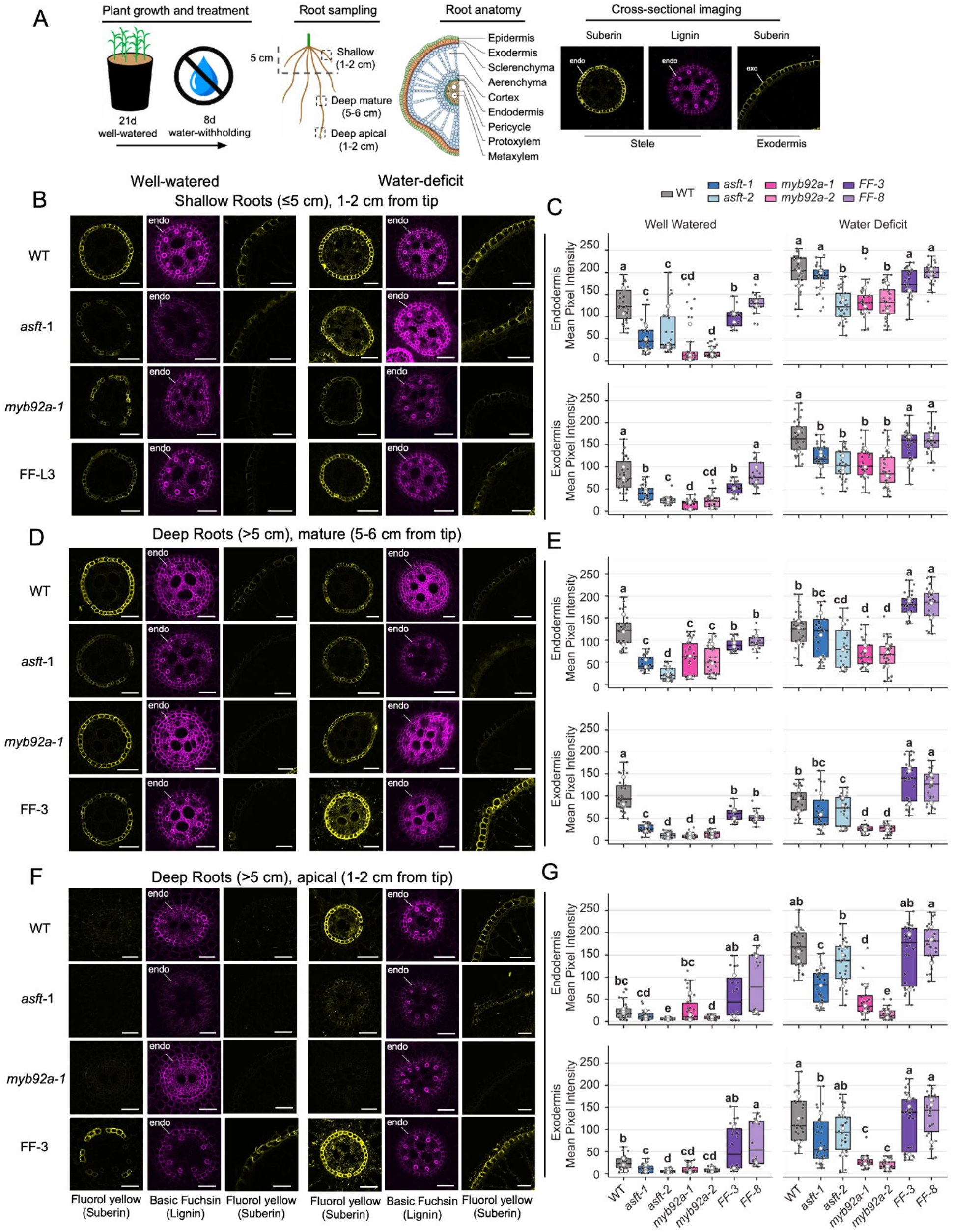
Cross sectional imaging and quantification of suberin in the endo- and exodermis of *asft*, *myb92a*, and *pASFT:MYB92b* feedforward lines under well-watered and water-deficit conditions. (*A*) Experimental design, root sampling strategy and schematic illustration of stained cross sections showing stele and endodermis or exodermis. Plants were grown under well-watered (WW) conditions for 21 d and then subjected to water deficit (WD) by withholding irrigation for 8 d. Root cross sections were collected at 1-2 cm from the root tip from shallow roots (<5 cm soil depth; and from deep roots (>5 cm soil depth) at mature (1, cm at 5-6 cm from the root tip) and young (at 1-2 cm from the root tip) regions. Sections were stained with Fluorol Yellow (yellow) to visualize suberin and Basic Fuchsin (magenta) to visualize lignin. All images were taken with the same settings. (*B*) Representative cross sections of shallow roots from WT, *asft-1, myb92a-1*, and *pASFT:MYB92b* feedforward (FF-3) lines under the two conditions. (*C*) Quantification of FY staining in the endodermis and exodermis of shallow roots. (*D,E*) Representative images (*D*) and quantification of endodermal and exodermal suberization (*E*) in the mature region of deep roots (5-6 cm from the root tip). (*F,G*) Representative images (*F*) and quantification (*G*) of suberization at the apical region of deep roots (1-2 cm from the root tip). Different letters on box plots indicate significant differences among genotypes within each water treatment based on one-way ANOVA followed by Games-Howell test (*P* < 0.05). Scale bars = 50 µm.

### Genetic manipulation of suberin biosynthesis alters spatial patterning of suberization under water deficit

To test whether the *pASFT:MYB92b* feedforward circuit alters position- and condition-dependent suberin deposition or if the knockout mutants display reduced suberization, we grew wild-type (WT) rice along with two independent *asft* mutants (*asft-1*, *asft-2*), *myb92a* mutants (*myb92a-1*, *myb92a-2*), and *pASFT:MYB92b feedforward* lines (*FF-L3, FF-L8*) under well-watered conditions for 21 d. One set of plants was subjected to a mild water-deficit for 8 d until leaf rolling, while the other set was continuously watered (Fig. 4*A*). Soil water loss during the dry down was similar across the genotypes, confirming that all plants experienced comparable water availability (*SI Appendix,* Fig.5*A*). Leaf relative water content (RWC) was used as an indicator of physiological water deficit. Leaf RWC declined, with significance for both treatment and genotype in two-way ANOVA(*SI Appendix,* Fig. 5*B*, Table 15). However, reductions by water deficit within genotypes were only significant in pairwise comparisons for both *myb92a* lines and *asft-2* (*SI Appendix,* Fig. 5*B*). Informed by the time course (Fig. 1), we considered root depth and spatial position effects in exodermis and endodermis barriers. Crown roots were cross sectioned and stained with FY and BF at three positions within the root system: shallow roots (≤ 5 cm length, 1-2 cm from the root tip), mature region of deep roots (> 5 cm length, 5-6 cm from the tip), and apical (younger) regions of deep roots (> 5 cm length,1-2 cm from the tip) (Fig. 4*A*).

**Figure 5.**
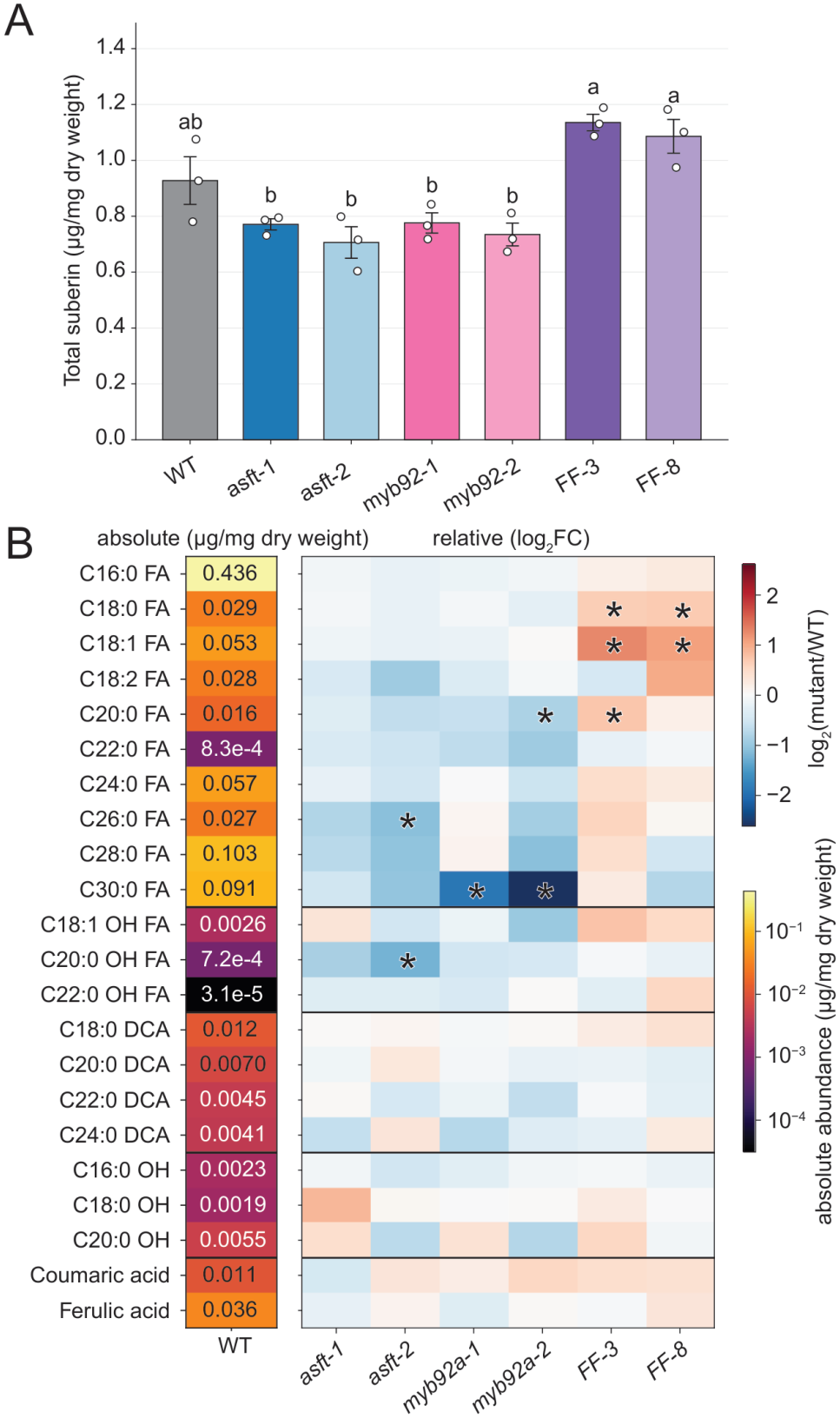
Suberin composition variation across genotypes under water deficit. (*A*) Total root suberin content in WT, *asft*, *myb92a* and *pASFT:MYB92b* feedforward lines quantified using GC-MS. (*B*) Analysis of individual suberin compounds including fatty acids, diacids, alcohols, ω-hydroxy acids, and aromatics in the same genotypes relative to WT. Data in *A* and *B* represent means plus standard error from three biological replicates. In *A*, different letters indicate significant differences among genotypes based on one-way ANOVA followed by Tukey’s HSD test (*P* < 0.05). In *B*, absolute values are the average ug per metabolite per mg dry weight of tissue for WT.

In well-watered pots, WT roots showed a continuous pattern of suberization in the endodermis and exodermis of shallow roots and mature regions of deep roots, whereas suberization was lower in the apical region of deep roots (Fig. 4*B-G*; *SI Appendix,* Fig. 6*B,C*). *asft* and *myb92a* mutants displayed significantly reduced endodermal and exodermal suberization in shallow and mature regions of deep roots, as compared to WT (Fig. 4*B-E*, *SI Appendix,* Fig. 6*B,C*), indicating roles in developmentally programmed suberization. *myb92a* mutants showing the strongest reduction in well-watered roots. Suberin deposition in the two feedforward lines was position and line dependent. In shallow roots, FF-8 showed suberin levels comparable to WT, whereas FF-3 showed reduced suberin in both barrier layers (Fig. 4*B,C*, *SI Appendix,* Fig. 6*B*). In the mature regions of deep roots, both feedforward lines were significantly less suberized than WT, but more than the *asft* and *myb92a* genotypes (Fig. 4*D,E*, *SI Appendix,* Fig. 6C). Notably, the WT, *asft*, and *myb92a* mutants showed little to no suberin in the apical regions of deep roots, whereas both feedforward lines exhibit detectable exodermal and endodermal suberization in this region, with a significant increase relative to WT in FF-8 (Fig. 4*F,G*, *SI Appendix,* Fig. 6D). This demonstrates that the synthetic feedforward circuit can promote suberization in the apical regions of deep roots under well-watered conditions.

**Figure 6.**
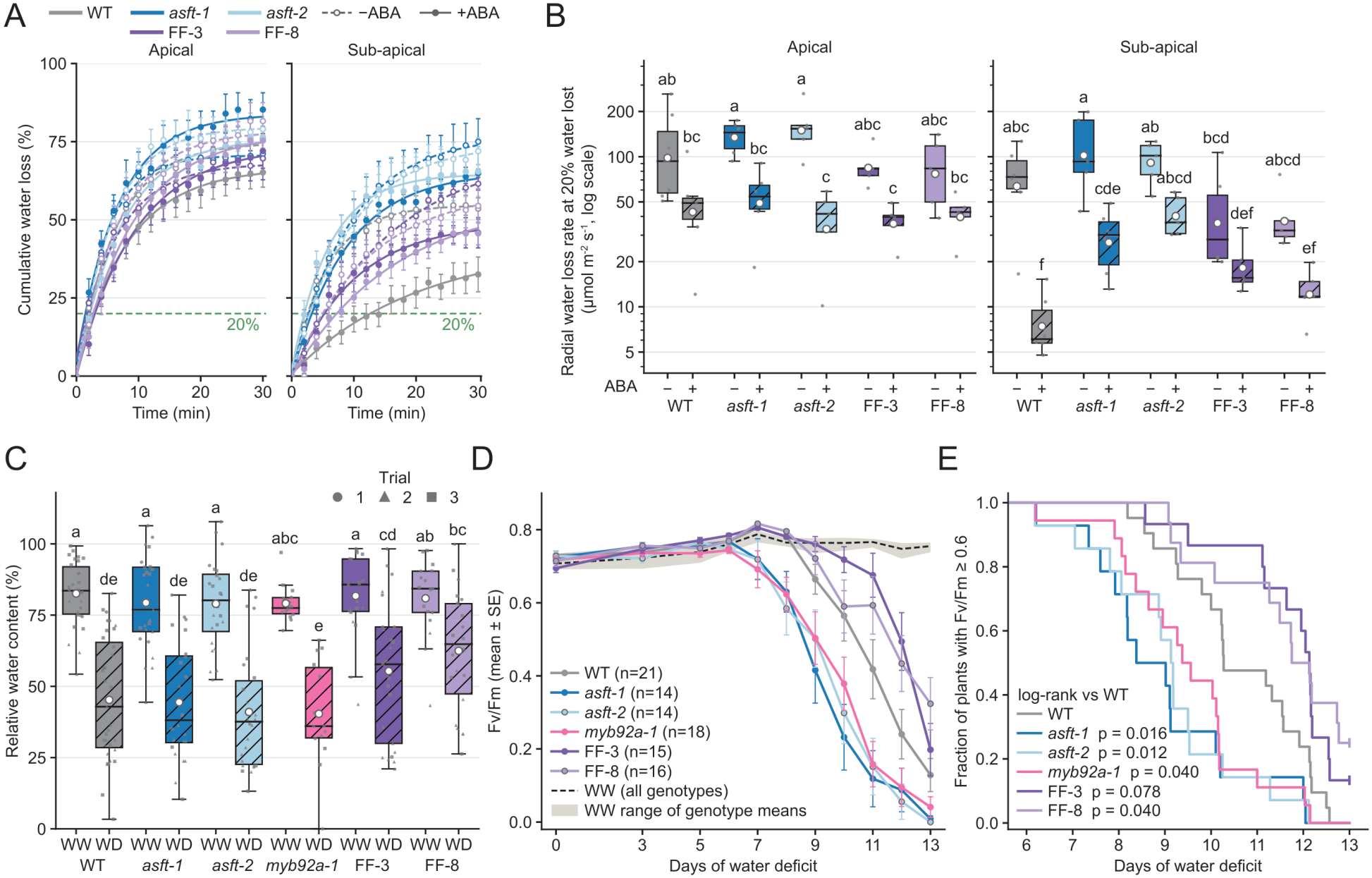
Altered suberin deposition affects leaf water status and photosynthetic efficiency under water-deficit. (*A*) Cumulative radial water loss of the 7-d old seedling crown apical root tip (1 cm; cut end sealed) and sub-apical region (next 1 cm segment; cut ends sealed), treated with 1 µM ABA or untreated (mock) for 24 h prior to sampling. (*B*) Log rate of radial water loss at time of 20% cumulative water loss for the apical and sub-apical regions. Groups sharing a letter are not significantly different (ANOVA; Tukey’s HSD pairwise comparisons, *p* < 0.05). (*C*) Leaf relative water content (RWC) in well-watered (WW, control) and water deficit (WD) treated plants across genotypes; groups sharing a letter are not significantly different by ANOVA with Tukey’s HSD. (*D*) Time-course Fv/Fm of 21-d old plants over 13 d under WW or WD treatment, plotted as mean ± standard error of mixed-genotype pots. (*D*) Proportion of photosynthetically active plants, defined as a Fv/Fm ≥ 0.6, relative to all plants of the same genotype. Significance was tested with log-rank Bonferroni adjusted against the WT for each individual genotype.

Under water deficit, suberin deposition was increased across the root system, including in the apical region of deep roots where little to no suberin was detected under well-watered conditions (Fig. 4*B-G*, *SI Appendix,* Fig. 6). In shallow roots, both *myb92a* mutants had significantly reduced endodermal and exodermal suberin compared to WT, whereas the reduction in suberin was significant in both cell layers of *asft-2* but only in exodermis of *asft-1* (Fig. 4*B,C*, *SI Appendix,* Fig. 6B). In contrast, the shallow roots of both feedforward lines showed suberin levels comparable to WT in both barrier cell layers (Fig. 4*B,C*). Genotype-dependent differences were most pronounced in the mature regions of deep roots, with *asft-2* and both *myb92a* mutants showing significantly reduced suberin, whereas the two feedforward lines showing significantly higher suberin deposition compared to WT in both barrier layers (Fig. 4*D,E*, *SI Appendix,* Fig. 6C). Water deficit strongly advanced endodermal and exodermal suberization towards the apical region of deep roots, where suberin was largely absent under well-watered conditions (Fig. 4*F,G*, *SI Appendix,* Fig. 6D). In this region, *myb92a* mutants and *asft-1* had significantly reduced suberin compared to WT, whereas *asft-2* and both feedforward lines showed no significant differences from WT (Fig. 4*F,G*, *SI Appendix,* Fig. 6D).

Together, these results show that the loss-of-function effect of *ASFT* and *MYB92a* on root barrier layer suberin deposition depends on root depth, distance from the apex, and water availability. Loss of *MYB92a* caused the stronger and most consistent reduction in drought-induced exodermal suberization, mainly in the mature and apical deeper roots, whereas the feedforward circuit enhanced suberin deposition in this region.

### Altered suberin deposition does not affect Casparian strip formation

To determine whether the altered suberin deposition in *asft*, *myb92a*, and feedforward lines is accompanied by changes in the lignified endodermal Casparian strip formation, we simultaneously stained the root cross-sections using BF to visualize lignin in the stele (Fig. 4*B,D,F*, *SI Appendix,* Fig. 6). BF staining was detected around protoxylem vessels and within the central stele but was variable in the deeper root sections. There was no consistent loss or alteration in the BF signal for the lignin Casparian strip in *asft* or *myb92a* mutants or the feedforward lines under well-watered or water deficit conditions at any position sampled (Fig. 4*B,D,F* and *SI Appendix,* Fig. 6). Notably, the lignified Casparian strip was also present in the apical regions of deep roots where suberin was almost absent under well-watered conditions (Fig. 4*F*, *SI Appendix,* Fig. 6D). These observations indicate that *ASFT* and *MYB92a* primarily regulate suberin deposition without altering the formation of the lignified endodermal Casparian strip.

### Chemical differences in root suberin under water deficit across genotypes

We next quantified the total root suberin and individual monomers by gas chromatography-mass spectrometry (GC-MS). Because the differences in suberin deposition among the genotypes were more pronounced under water deficit, we performed this analysis on water deficit-treated root systems (Fig. 5). Total suberin content differed among the genotypes, with both feedforward lines showing significantly higher levels than the *asft* and *myb92a* mutants, whereas WT had an intermediate level (Fig. 5*A*). The non-significant difference between the WT and other genotypes in total suberin may reflect use of the whole root system in the metabolite analysis, as histochemical staining of deep roots exposed the variable spatial patterning between genotypes (Figs. 1 and 4; *SI Appendix* Table 12).

Analysis of the major suberin monomer classes showed that the differences in the total composition were almost entirely accounted by the aliphatic fatty acids, which comprise the majority of suberin released in the extraction, whereas classes including diacids, alcohols, ω-hydroxy-acids and aromatics were less abundant with no significant difference between the genotypes (*SI Appendix,* Fig. 5*C*). Considering the individual monomers, both feedforward lines accumulated significantly higher C18:0 and C18:1 fatty acids compared to the WT, whereas the *myb92a* mutants exhibited a significant reduction in the very long chain fatty acid C30:0 (Fig. 5*B*). This chemical analysis validates the importance of *ASFT* and *MYB92a* in suberin biosynthesis and deposition in whole rice root systems under water deficit, particularly on total and fatty acid forms when contrasted with the significantly higher abundance in the feed forward genotypes.

### Enhanced root suberization alters water retention in seedlings and maintains photosynthetic efficiency under prolonged water deficit

The histochemical staining analyses suggest changes in barrier development in deeper roots, which could influence root water retention. To compare genotype distinctions in functional barrier strength, we monitored radial water loss of root tip regions of seedlings following ABA treatment as compared to mock treatment control. Radial water retention was assessed by the change in weight of one-centimeter root regions over time of apical (0-1 cm) and sub-apical (1-2 cm) root tip regions (*SI Appendix,* Fig. 7). There were negligible differences in cumulative water loss from the apical region across genotypes, consistent with lack of observed apical suberin deposition (Fig. 6*A*; *SI Appendix,* Fig. 7*B-D*). In the sub-apical region of WT roots, ABA-induced suberin deposition was associated with higher water retention in WT (Fig. 6*A*; *SI Appendix,* Fig. 7*B*). *asft* showed comparable water loss in the sub apical root region with or without ABA treatment, indicating little to no functional barrier in this region (Fig. 6*A*, *SI Appendix,* Fig. 7*C*). Both ABA and mock treated feedforward lines showed enhanced water retention in the sub-apical region, but to a lesser extent than the ABA-treated WT (Fig 6*A*).

The radial water loss rate was calculated at the timepoint each individual root segment reached 20% cumulative water loss, which was then compared across genotype and treatment for the same root regions (Fig. 6*B*). Apical root regions showed a significant treatment effect for *asft,* but not for WT or the feedforward lines, with no genotypic effects across individual treatments (Fig. 6*B*). Sub-apical roots showed significant ABA treatment effects in WT, *asft-1*, and *FF-3* but no mock treatment genotypic effects (Fig. 6*B*). We observed that sub-apical regions of ABA treated WT seedlings had significantly reduced radial water loss rates relative to *asft*, whereas the sub-apical root tip regions of feedforward lines were not significantly different to WT or *asft* (Fig. 6*B*).

Next, we evaluated whether the differences in root barrier suberization influenced leaf water status or photosystem II quantum efficiency (Fv/Fm) as a result of water deficit. We found no significant genotypic differences across the genotypes in days until 50% of water deficit pots show leaf rolling (50% leaf rolling), shoot elongation, or root to shoot ratio (*SI Appendix*, Fig. 8, Table 24). We measured leaf RWC on the day of 50% leaf rolling across two additional greenhouse experiments following our imaging and metabolomics experiment (SI Appendix, Fig 5), however there was significant variation between trials (three-way ANOVA, treatment x trial *p* <0.001) (Fig. 6*C*). Notably, there was significant interaction between genotype and treatment (three-way ANOVA *p* = 0.002), with the reduction of leaf RWC under water-deficit comparable for WT, *asft*, and *myb92a-1* while weaker in the feedforward lines, though only significantly different in *FF-8* as compared to WT (Fig. 6*C*). To further assess physiological impact of the altered barriers, we measured *F_v_/F_m_* daily during water deficit until 5 d beyond 50% leaf rolling. The *F_v_/F_m_* decline in *asft* and *myb92a* preceded leaf rolling by 2 d, whereas that of the WT and feedforward lines began 1 d post leaf rolling (Fig. 6*D-E*). These results indicate that both the spatial establishment and strength of suberin barriers has potential to impact photosynthetic output under water limitation.

## Discussion

Root suberization is an important response to water limitation as it regulates radial water movement across the root and can help restrict water loss as the soil dries (7). However, this response is spatially regulated across the root system as the different parts of the root system (shallow versus deep) experience different magnitudes of water deficiency. Here, we show that root suberization is not a uniform response across the root system, but is dynamically patterned according to local water availability and root developmental stage. During progressive water-deficit, the shallow soil dries earlier and reaches lower water potential than the deeper soil layers (Fig. 1*B*), which induces local ABA response in shallow roots (Fig. 2*A-B*). This local ABA response may contribute to reduced growth of shallow roots while promoting barrier formation, while the deeper roots continue to grow for an extended period of time to explore water. These findings suggest that different regions of the same root system exhibit distinct developmental and transcriptional responses depending upon local water regime (13). These spatial responses could be particularly important for developing rice varieties which maintain high yields under alternate wetting and drying irrigation regimes, an approach to reduce water use and paddy methane emissions, but that are susceptible to yield penalties if soils dry below certain water potential thresholds (3).

To characterize the genetic basis of this spatial suberin response, we used loss-of-function mutants of *ASFT* and *MYB92a,* identified previously in our co-expression network module (8). *MYB92a* was previously shown to regulate endodermal suberization (22), however, its role in drought response had not been shown and prior studies did not observe differences in exodermal suberization (20). Our study shows that *ASFT* and *MYB92a* do not only control endodermal suberin, but also exodermal suberin formation in rice (Fig. 4). In particular, both *asft* and *myb92a* mutants showed strongly reduced drought-induced suberization in the apical regions of deep roots where WT developed clear endodermal and exodermal suberized barriers (Fig. 4*F,G*). The stronger reduction in suberin in the *myb92a* mutants is consistent with a role as a transcriptional regulator of multiple suberin biosynthesis genes. *ASFT* specifically catalyzes the formation of ferulate esters to facilitate the cross-linking of aliphatic and aromatic suberin compounds into a functional polymer (25, 32, 33). Despite reduced suberin staining and total suberin metabolites in the *asft* mutants, we did not observe a significant reduction in total ferulic or coumaric acid in these genotypes (Fig. 4*B,C* and *5A,B* and SI Appendix Fig. *B,C*). Ferulation is associated with suberin crosslinking (15), the loss of *ASFT* may affect the cross-linking of ferulate into aliphatic suberin polymers without a total reduction in ferulate. Our extraction method may have been inefficient in the release of ferulate from the suberin polymers. Moreover the use of the complete root system for metabolite analysis may obscure spatial distinctions in suberin composition. Nonetheless, we find that the genetic manipulation of suberin was consequential to barrier functionality and shoot physiology under water-deficit (Fig. 6), consistent with the reduced water retention in *asft* mutants in the potato periderm due to reduced barrier strength (25, 32, 33).

To characterize the broader impacts of differential suberized barriers, we engineered lines using a feedforward circuit in which *MYB92b* was expressed under the control of *ASFT* promoter after testing that *MYB92b* can activate *ASFT* expression (Fig. 3). The feedforward lines significantly enhanced endodermal and exodermal suberization in the mature regions of deep roots under water deficit, and apically increased suberization in response to ABA treatment on plates (Fig. 4*D-G*, *SI Appendix* Fig. 7). This provides a unique system to test the physiological impacts of extended suberized barriers, and demonstrates that these barriers can be spatially and conditionally engineered. This engineering showed benefits to leaf relative water content and maintenance of photosynthetic efficiency during prolonged water-deficit treatment (Figure 6). This, alongside the *asft* and *myb92a* characterization is consistent that the suberin barrier is required for drought tolerance in rice as it is in tomato (6). The beneficial water and photosynthetic phenotypes show promise as a strategy for engineering drought tolerance, but would require field-grown characterization. Feasibly, varied levels in the barrier induction or composition that could come from a stronger or weaker feedforward circuit, and use of other transcription factors or gene promoters in the suberin regulatory network, or synthetic tools that boost expression, could provide a gradient of genotypes to evaluate for stress resilience.

Finally, while we focus here on the suberized barrier response, other cell type responses to drought, such as formation of cortical aerenchyma or lignification of endodermis, sclerenchyma, or xylem, may exhibit similar response patterns across rice root systems. Finally, it is still unresolved how the rice plants re-initiate root growth upon watering, and how much the changes initiated during the water deficit stress persist into recovery.

## Materials and Methods

### Genetic material

For the time course transcriptomics experiment, *Oryza sativa* ssp. *japonica* cv. Nipponbare rice carrying the *pLSI:GFP-FLAG-RPL18* transgene (8) was used. For the remainder of experiments with CRISPR mutants and transgenic lines, *Oryza sativa japonica* cv Kitaake was used. All genetic material (seed) used in each experiment was bulked under standard conditions at the same time in a temperature and humidity controlled greenhouse (Riverside, CA, USA) (8).

### Greenhouse plant growth and collection

#### Transcriptomics and staining time course experiment

Rice seeds were imbibed with water and kept for 3 d in the dark at 28 ± 2°C to germinate and then transplanted into pots (16 cm height, 15 cm diameter), with 6 plants per pot arranged in a circle in a greenhouse (day 28 °C, night 20 °C temperatures) in Riverside, CA in May 2023. Pots were filled with Profile® Greens Grade™ porous ceramic substrate that was water-saturated at planting and kept hydrated by bottom watering in trays (4 cm water depth) using fertilized water (Peters Excel: 21-5-20 at 100 ppm N). After 23 d of growth, day 0 well-watered (D0) plants were collected at solar noon. The weight of each pot was measured. For collection, one root system from each pot was placed in 100% methanol for suberin staining. The remaining plants were quickly laid out next to a ruler, roots were cut at 5 cm below the root-crown junction, and frozen in liquid N_2_ as the “deep” sample. The remaining portion of the roots were cut off at the base of the root-crown junction and collected into liquid N_2_ as the “shallow” sample. Water was withheld after day 0 collection, and collections were repeated daily until 50% leaf rolling, which occurred on day 8 of the water deficit treatment (D1 to D8). On day 8, parallel continuously well-watered control plants were also collected (WW8). Each collection consisted of 5 separate pots whose position in the greenhouse was randomized and considered individual replicates. For the root system cross section imaging and metabolomics, plants were grown as described above, except that water deficit stress was initiated after 21 d of growth. Root systems were gently shaken to remove clinging Profile substrate. For monitoring plant growth and physiology, seeds were imbibed in liquid smoke (5% v/v, Clogin SKU: Natural Hickory Flavor) to promote even germination, and each pot contained 5 plants with three genotypes. Otherwise, plants were grown as described above. Phenotyping was at solar noon on the day that 50% of all pots showed leaf rolling. For these experiments, plants were grown in summer and winter 2026 in the same greenhouse as the time-course, metabolomics, and cross-sectional imaging experiments, with supplemental lighting to maintain 16 h illumination per day length for both experiments.

### Sterile media growth and ABA treatments

Seeds were dehusked, sterilized in 50% (v/v) bleach for 8 min and rinsed 5 times with sterile water. Square Petri plates (150 mm) were filled with 60 mL 0.5x Murashige and Skoog media at pH 5.8, 0.8% (w/v) phytoagar, supplemented with 0 or 1% (w/v) sucrose. 1 µM ABA ((+)-2-cis,4-trans-abscisic acid, Sigma Aldrich, 862169) prepared as a stock solution at 1000x concentration in 100% (v/v) ethanol and added to cooled media after autoclaving. An equivalent amount of ethanol was added to the media for mock treatments. Seeds were inserted into the solid media endosperm-first so that the embryo was aligned with the media surface. Growth was in a Percival growth chamber set at 30 °C in 16 h light (approximately 100 μmoles/m^2^/sec).

#### Initial CRISPR mutant characterization

Seedlings were grown for 2 d on medium containing 1% sucrose; followed by 2 d growth on the same medium supplemented with 1 µM ABA, after which primary roots were collected.

#### RUBY response, radial water loss, and plate-based suberin staining

Sterilized seeds were transferred to plates as described above and grown for 2 d, then 5-7 similar size seedling were transferred to a fresh plate, aligned 4 cm from the top of the plate, which was vertically-placed in the growth chamber for 4 d, at which time seedlings were transferred to plates additionally containing 1 µM ABA or no ABA (mock), and grown for 1 d. Visible red pigmentation of *pASFT:RUBY* seedling roots and root cross sections were imaged on blue felt for display, or immediately cross-sectioned and imaged after harvesting. For suberin quantification, roots were harvested and stained for suberin as described below under *Whole-mount suberin visualization with Typhoon Imager.* For the radial water loss assay, seedlings were harvested by cutting into defined root segments and processed as described under *Root radial water loss measurement*.

### Soil water potential

A sample of the substrate was sent to METER Group, Inc. (Pullman, WA, USA) and data for a soil moisture curve was generated. To do so, water was added to dry Profile to create samples of known gravimetric water content (GWC) in g H_2_0 / g Profile and then measured for water potential using a WP4C (METER Group, Pullman, WA, USA) (*SI Appendix Table 3*). The GWC showed a linear relationship with the inverse of the negative water potential (R^2^ = 0.99). This regression generated the equation:

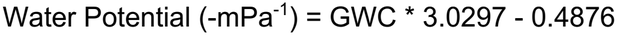

For total pot water content, the amount of water was measured by weighing the dry pots before planting, followed by weighing water-saturated pots before planting. Finally each pot was weighed at the time of harvest. To collect “local” GWC values, a 50 mL plastic centrifuge tube was used. For the shallow part of the pot, the tube was inserted into the center of the pot to a depth of 5 cm and carefully scooped out. Then the pot was dumped out horizontally and a similar amount of profile from the bottom of the pot was collected in a separate tube. These tubes were weighed, allowed to dry completely in a 50 °C oven, then re-weighed.

### RNA sequencing

RNA extraction and library preparation were performed as previously described (8, 34) for at least three of five replicates collected at each time point. Briefly, tissue samples were ground in a mortar and pestle under liquid N_2_ and hydrated in a lysis buffer (100 mM Tris-HCl, 1 M LiCl, 10 mM EDTA, 1% (w/v) sodium dodecyl sulfate, 5 mM dithiothreitol and 0.5% (v/v) 2-mercaptoethanol). Polyadenylated mRNA was captured using biotinylated oligo dT (IDT) and streptavidin magnetic beads (NEB, Cat. No. S1420S). mRNAs were fragmented by heating in the presence of Mg^+2^, reverse transcribed and used in the RNA-seq library preparation. Indexed Illumina sequencing adapters were ligated to the cDNA and libraries were amplified with 15 cycles of PCR. Libraries were pooled and sequenced in with 150 bp paired-end reads on a Illumina Nova Seq platform. Library quality was evaluated using FastQC (https://www.bioinformatics.babraham.ac.uk/projects/fastqc/). Transcripts were quantified using Kallisto version 0.48.0 (35) using the IRGP-1.0 transcriptome version 2024-1-11 from RAP-DB (https://rapdb.dna.affrc.go.jp/download/irgsp1.html), with 83% (±1.6 standard deviation) pseudoalignment rates and at least 8 million aligned reads per library. Isoform counts were summed across genes and combined into a single count table. At this point, libraries which had outlying low Q20 and GC content were excluded from analysis. This count table was filtered to genes with TPM > 5 and coefficient of variation > 0.3 before principal component analysis in R.

### Whole-mount suberin visualization with Typhoon Imager

Suberin was visualized using the lipophilic fluorescent dye Fluorol Yellow 088 (Santa Cruz Biotech, sc-215052) (0.01% (w/v) in methanol), followed by rinsing in methanol. Samples were counterstained with the callose stain Aniline Blue (Sigma Aldrich 415049) (0.5% [w/v] in 99% methanol). Both the stain and counterstain were vacuum infiltrated 3 times, and then incubated on an orbital shaker for 1 h at room temperature in the dark. Samples were rinsed with water, placed on the stage, and covered with plexiglass or plastic wrap prior to imaging on an Amersham Typhoon RGB (Cytiva) scanner using the Fluorescence mode with the Cy2 channel to capture Fluorol Yellow and Cy5 channel to capture autofluorescence, both set at 300 photomultiplier tube voltage. For imaging mature plants,whole root systems attached to the shoot crown were bisected along the median longitudinal plane. To lay out root systems on the stage, the root systems were floated in a Pyrex dish filled with water, individual roots separated, and then covered with a paper towel. The roots and paper towel were lifted together out of the water and transferred to the stage root side down, then the paper towel was removed. Root images were processed using Root Analysis Tool (RAT) https://github.com/alexborowsky/root-analysis-tool. Briefly, root systems were segmented using the Cy5 channel, auto-traced with manual correction, then Cy2 signal and root length were calculated for each root and tabulated.

### Phylogenetic analysis

A phylogeny of suberin-regulating MYB transcription factors was generated with established methods (36). A collection of representative plant proteomes was searched with BLAST (37) with the AtMYB92 (AT5G10280) sequence, which recovered all other AtMYBs known to be members of the three described MYB clades (7). A protein sequence alignment was generated with mafft (38) and a draft tree with FastTree (39). Alignment was repeated with a monophyletic subtree which included all three clades, trimming to conserved and phylogenetically informative sites with clipkit (40), and maximum likelihood tree inference with RAxML (41). Branches with bootstrap support < 25 were collapsed.

### Generation of mutants with CRISPR-Cas9

*asft* (Os11g0507200) and *myb92a* (Os02g0754400) mutants were generated by transforming Kitaake rice with a vector containing specific Guide (g)RNAs (*SI Appendix Table 6*), Cas9, and Hygromycin resistance (42). The vector for *myb92a* was synthesized by GenScript. The vector for *asft* was assembled with a Golden Gate cloning approach to first insert annealed oligos corresponding to the specific gRNA sequence into a level 1 vector containing the gRNA scaffold and a tRNA sequence. These were assembled into a Gateway Entry vector with the *OsU6.1* promoter. This entry vector was then mobilized into pBY02-Cas9, a plant expression vector carrying a hygromycin resistance and Cas9 genes (42). These were transformed into rice through callus transformation as previously described (42). We screened T1 seedlings for mutations by PCR and Sanger sequencing of regions surrounding the gRNA target sequences and for segregation of the transgene cassette by PCR against Cas9.

### DAP-seq network analysis

DAP-seq coverage and peak calls were obtained from the multiDAP dataset of (23), GEO superseries GSE299028, using the provided .bw and .narrowPeak files as is. A gene was identified as a target of a given TF if a peak was present −2,000 to +500 bp of its start codon. Enrichment was tested against the background of 34,278 rice genes that had at least one peak from any TF in the database. Of the 208 genes in the Suberin coexpression module from (8), 169 had mapped MSU IDs, and 152 were present in the background genes as defined. Fisher’s exact test (one sided) was conducted on target/non-target and module/non-module across the background genes. To build the network, the 111 module genes bound by at least one TF (197 edges; 86 bound by both) were shown, with node fill set to the maximum DAP-seq fold-enrichment for peaks in the target gene region with a force directed layout.

### Transactivation assays in *Nicotiana benthamiana*

The Golden Gate MoClo (43) toolkit was used to create plasmids with the 35S promoter to drive coding sequences of mTurquoise2-MYB92b and mTurquoise2-SV40 NLS as a control. The *ASFT* promoter was cloned to drive NLS-3xmVenus (Addgene #112074). Plasmids were transformed into *Agrobacterium tumefaciens* GV3101, grown overnight and resuspended in Tobacco Infiltration (TI) Buffer (10 mM MES, pH 5.7; 10 mM MgCl_2_) and then infiltrated in 3-4 week old *N. benthamiana* leaves in mixtures, with the MYB92b or NLS plasmid, pASFT:3xVenus plasmid at OD 0.3, and a plasmid carrying the P19 silencing suppressor at OD 0.2. Three to four leaf discs per infiltration were collected in 96 well plates 3 d post infiltration and fluorescence of mTurquoise and Venus fluorescent proteins were quantified with a Tecan Spark plate reader.

### Generation of transgenic lines

First, several new level 0 Golden Gate MoClo (43) modules were created. The *ASFT* promoter and 5’ untranslated region (UTR) (2512 nt, including 92 bp 5’ UTR) was cloned into a level 0 Promoter + 5’ UTR vector after PCR amplification from genomic DNA of *Oryza sativa* japonica cv Nipponbare. This construct is referred to as *pASFT*. The *MYB92b* (*Os08g0486300*) coding sequence (CDS) was codon optimized for rice (Codon Optimization Tool, IDT) and synthesized by Twist Biosciences before cloning into a level 0 CDS2 vector. The synthetic RUBY reporter sequence, a polycistronic construct for betalin biosynthesis linking *CYP76AD1*, *DODA,* and *glucosyltransferase* genes from *Beta vulgaris* with P2A cleavage peptides, was amplified in three parts from the original plasmid (31), cloned into 3 level −1 vectors, then cloned into a level 0 CDS vector. To create the feedforward lines (*pASFT:mTURQ-MYB92b*), the described *pASFT* clone was fused with the CDS of the modified *Aequorea victoria* green fluorescent protein called mTurquoise2 (44) followed by the *MYB92b* coding sequence, in a level 1 construct. To create the *pASFT:RUBY* reporter, the *ASFT* promoter and RUBY CDS were fused in a level 1 construct. Finally, the level 1 constructs were combined into a level 2 construct together with a hygromycin resistance gene. These level 2 constructs were transformed into rice at the UC Davis Plant Transformation Facility (*pASFT:MYB92b*) or using the protocol from (45) with modifications described at https://langdalelab.com/wp-content/uploads/2018/06/kitaake-rice-transformation.pdf (*pASFT:RUBY*).

### Histochemical staining and imaging of root sections

Root cross-sections were prepared and stained as previously described (46). Roots were fixed in 4% (w/v) paraformaldehyde (Sigma-Aldrich, Cat. No. 158127) followed by washing with Phosphate Buffered Saline, and cleared in ClearSee 10% (w/v) xylitol, 15% (w/v) sodium deoxycholate, and 25% (w/v) urea in deionized water). One to 2 cm root segments from the region of interest were embedded in 4% (w/v) agarose and cut into 120 µm sections using a vibratome (EMS 5000 Tissue Slicer). For suberin staining, sections were briefly rinsed in deionized water, incubated in 0.01% Fluorol Yellow 088 (FY) solubilized in 96% (v/v) ethanol for 30 min, and washed twice with 50% (v/v) ethanol, and rinsed once in deionized water. Sections were stained for lignin with 0.2% (w/v) Basic Fuchsin (BF; Fisher Scientific, Cat. No. A1295206) (for lignin) dissolved in ClearSee for 1 h, followed by 3-4 washes with ClearSee including a final wash for at least 1h. Imaging was performed using a Zeiss LSM880 confocal microscope with Fluorol Yellow excitation at 488 nm, emission 520-550 nm, and BF excitation at 561 nm, emission 600-700 nm in sequential scans. Suberin fluorescence intensity was quantified using Fiji/ImageJ software by measuring the mean pixel intensity from the uniformly suberized cells. Normalization was done by subtracting the mean background pixel intensity measured from a nearby non-fluorescent region from the mean FY pixel intensity.

### Suberin metabolite analysis

Root suberin monomer composition was analyzed following previously described protocols (47, 48) with minor modifications. In brief, root tissues harvested from plants grown in pots in the greenhouse were thoroughly cleaned, dried and then freeze dried using a lyophilizer for 72 h, to achieve a stable dry weight. To remove the soluble lipids and other components, approximately 30 mg of dry root tissue was incubated in hot isopropanol at 85 °C for 30 min followed by sequential serial extractions in chloroform:methanol (2:1, 1:1, then 1:2) and pure methanol, each for 24 h with gentle shaking. The resulting insoluble root residue was dried in a fume hood for 2-3 days and depolymerized by use of 5% (v/v) sulfuric acid in methanol containing 10 µg each of heptadecanoic acid (C17:0), pentadecanol (C15:0-OH), and C15-hydroxypentadecanoic acid (ω-OH-C15:0) as internal standards, by incubation for 3 h at 85 °C. After cooling to room temperature, 2.5% (w/v) NaCl and methyl *tert*-butyl ether (MTBE; Sigma-Aldrich, Cat. No. 650560) were added and samples were allowed to phase separate at room temperature. The upper MTBE phase was transferred to a new glass tube, and 100 mM Tris base (pH 8.0) containing 0.09% (w/v) NaCl was added. Following phase separation, the upper organic phase was collected and evaporated under a gentle stream of nitrogen. Derivatization was performed by adding 100 µL of 99% (v/v) N,O-Bis(trimethylsilyl)trifluoroacetamide, containing 1% (v/v) trimethylchlorosilane (Supelco, Cat. No. B-023) and incubating samples at 110 °C for 15 min. After evaporation under nitrogen gas, samples were reconstituted in 250 µL heptane:toluene (1:1, v/v) and 2 µl was used for the analysis. The GC-MS analysis was performed using coupled Thermo 1310 and Thermo Fisher ISQ9000 mass spectrometers. Chromatographic separation of metabolites was carried out on a 30 m × 0.25 mm x 0.25 μm Thermo TG5SilMS column prior to mass determination. Chromeleon software was used to process the data. Suberin monomers were detected based on retention time and mass spectra by comparison with an in-house library of suberin monomers and the US National Institute of Standards and Technology (NIST) database. Quantification of individual monomers was done by multiplying the internal standard amount with the peak area of the monomer and dividing by the peak area of the internal standard with further normalization to per mg dry weight by dividing the total ug dry weight amount of each sample.

### Leaf relative water content (RWC)

Leaf RWC was measured using the standard gravimetric method. The third fully expanded leaf was carefully collected from individual plants at the end of treatments and immediately weighed to determine fresh weight (FW). Samples were then immersed in deionized water and incubated until fully hydrated, after which excess surface water was gently removed and the samples were weighed to determine turgid weight (TW), oven-dried for 72 h at 60 °C and reweighed to determine dry weight (DW). Percentage leaf relative water content was calculated as:

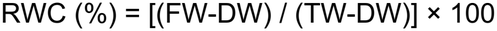

### Root cumulative radial water loss measurement and radial water loss rate calculations

Plate-grown seedlings were removed from plates, root systems gently patted dry and crown roots were cut into 1 cm segments defined as apical (0 to 1 cm from the tip; or sub-apical ( 1 to 2 cm from tip). Cut sites were immediately sealed with vacuum grease to limit axial water loss. Each segment was weighed on a 0.1 mg accuracy analytical balance (Mettler AJ100) with the chamber closed, at room temperature, beginning at time 0, and the subsequent every 30 sec for 30 min. Time 0 was used as the Fresh weight (FW). Only one root segment was used per plant. Cumulative water loss was calculated as:

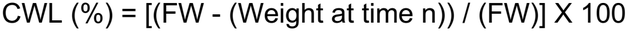

Freshly harvested 1 cm root segments (*n* = 5 to 7) for apical and sub-apical regions under each treatment were immediately measured for their diameter to calculate the root surface area (SA) not covered in vacuum grease with the equation:

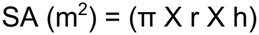

The raw cumulative water loss at a given time *n* was converted into µmol H_2_O with the equation:

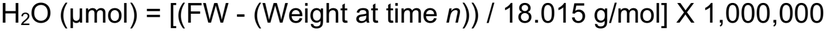

Cumulative radial water loss (CRWL) was calculated as:

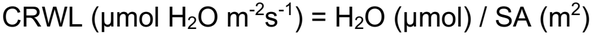

Cumulative radial water loss curves were generated and fit to an exponential curve ( y = A(1 − e^(−k(t + t_0_)))) to determine radial water loss rate at 20% cumulative water loss independently for each genotype, treatment, and root segment. The radial water loss rate was log(10) transformed before statistical analyses were performed.

### Root and shoot biomass and root:shoot ratio

The fresh-weight and dry weight was recorded for each complete root and shoot system harvested as described in *Greenhouse cultivation and treatments*. The root:shoot ratio was calculated from the determined fresh-weight and dry-weight by dividing the root biomass by the shoot biomass.

### Measurement of leaf Photosystem II reaction center maximum quantum efficiency

The ratio of variable to maximum fluorescence (*F_v_/F_m_*) was measured daily 2 h before solar noon using dark adapted leaves for one representative plant of each genotype in independent pots (*n* = 14 to 21). Briefly, Leaf Clips (Qubit Systems, Item #Z996) were attached to dark-adapt leaves for 10 min using wooden stakes as props. measuring using a Qubit Systems Z991 FluorPen at 470 nm excitation and 697 to 750 nm emission.

## Acknowledgements

We thank Garo Akmakjian, Sjors van der Horst, and Victoria Vazquez Vicuña for experimental assistance; Members of the Bailey-Serres, Brady, and Nagel lab for discussions. We thank Kaisa Kajala and the Experimental and Computational Plant Development Group at Utrecht University for hosting A.T.B. We thank Jenn Brophy for lab space and reagents for the *N. benthamiana* experiments and RNA sequencing. We thank Shrikaar Kambhampati and Joseph Noel of the Salk Institute for valuable discussions on metabolomics and performing a test run on our samples. Funding support for this work: NSF PGRP grants IOS-1856749 and 2119820 to J.B.-S. and S.M.B. and 1936492 to J.B.-S. and B.Y.; NSF DGE-1922642 National Training Research (NRT) funding to A.T.B.; USDA NIFA Predoctoral Fellowship Award 1026477 to A.T.B.; NSF Postdoctoral Research Fellowship in Biology Award 2506370 to A.T.B.; Plant Cell Atlas NSF Research Coordination Network (RCN) 2420360 to Sue Rhee. We thank UCR Institute of Integrative Genome Biology Metabolomics Core for help with suberin monomer analysis and the UCR High Performance Computing Center for its infrastructure, supported by NSF MRI-2215705, NSF MRI-1429826, and NIH 1S10OD016290-01A1.

## Author contributions

A.T.B., A.C.P., S.A.Z., E.K.G., S.M.B., and J.B.-S. designed research; A.T.B., S.A.Z., and E.K.G. performed research; B.Y., S.N.C., Z.Z., and B.L. generated transgenic lines; A.T.B., S.A.Z., E.K.G., and A.B. analyzed data; E.L.N. and M.C. contributed to genotyping; E.L.N., V.K., and A.B.C. contributed to suberin staining and greenhouse experiments; and A.T.B., S.A.Z., E.K.G. and J.B.-S. wrote the paper.

## SI Appendix Data Tables

**1. Water status:** Pot and substrate water status during the water-deficit time course

**2. RNA-seq QC:** RNA-seq libraries: read counts and pseudoalignment

**3. Water potential curve:** Moisture release curve of the growth substrate

**4. TPM values:** Gene expression in the water-deficit time course (transcripts per million)

**5. Gene sets:** Gene sets used for expression summaries

**6. Primers and plasmids:** CRISPR guide RNAs, primers and plasmids

**7. Fig. 1C, 2 transcriptomes:** Principal components and gene set expression of root transcriptomes

**8. Fig. 1D root length:** Crown root length over the water-deficit time course

**9. Fig. 1F-G FY profiles:** Fluorol Yellow signal along individual roots in the water-deficit time course

**10. Fig. 3B MYB translatomes:** Translatome abundance of rice suberin-clade MYB genes across root cell populations

**11. Fig. 3D. transactivation:** Transactivation of the ASFT promoter by MYB92b in Nicotiana benthamiana

**12. Fig. 4 FY intensity:** Fluorol Yellow intensity in the endodermis and exodermis of root cross sections

**13. Fig. 5 and SI Fig. 5. suberin metabolites:** Root suberin monomers quantified by GC-MS

**14. Fig. 6A-B radial water loss:** Radial water loss of crown root segments

**15. Fig. 6C, SI Fig. 5B leaf RWC:** Leaf relative water content in three greenhouse experiments

**16. Fig. 6D-E FvFm:** Photosystem II efficiency (Fv/Fm) during extended water deficit

**17. SI Fig. 2B FY mutants:** Fluorol Yellow staining of ABA-treated *asft* and *myb92a* seedling roots

**18. SI Fig 3. MYB phylogeny:** Phylogeny of suberin-regulating MYB proteins across land plants

**19. SI Fig 4A. DAP-seq targets:** DAP-seq binding of MYB107 and MYB92b to the water-deficit suberin coexpression module

**20. SI Fig 5A. Soil moisture:** Soil moisture loss under well-watered and water-deficit conditions

**21. SI Fig 7. FY profiles:** Fluorol Yellow signal along seedling crown roots with and without ABA

**22. SI Fig 7. FY sections:** Fluorol Yellow signal in 1 cm sections of seedling crown roots

**23. SI Fig 8. Growth:** Shoot height and root:shoot ratio in the greenhouse water-deficit experiment

**24. SI Table 24. Time to leaf rolling** Time to leaf rolling under water deficit in mixed-genotype pots

