## Supplementary material for "A synthetic feedforward circuit enhances the spatially-regulated drought-induced suberin barrier in the rice root system": SI Appendix Figures

***Corresponding author**
Julia Bailey-Serres
Department of Botany and Plant Sciences, Center for Plant Cell Biology, University of California, Riverside, CA 92521, USA serres@ucr.edu


### This file includes:

SI Appendix Figs. 1 to 8 with legends

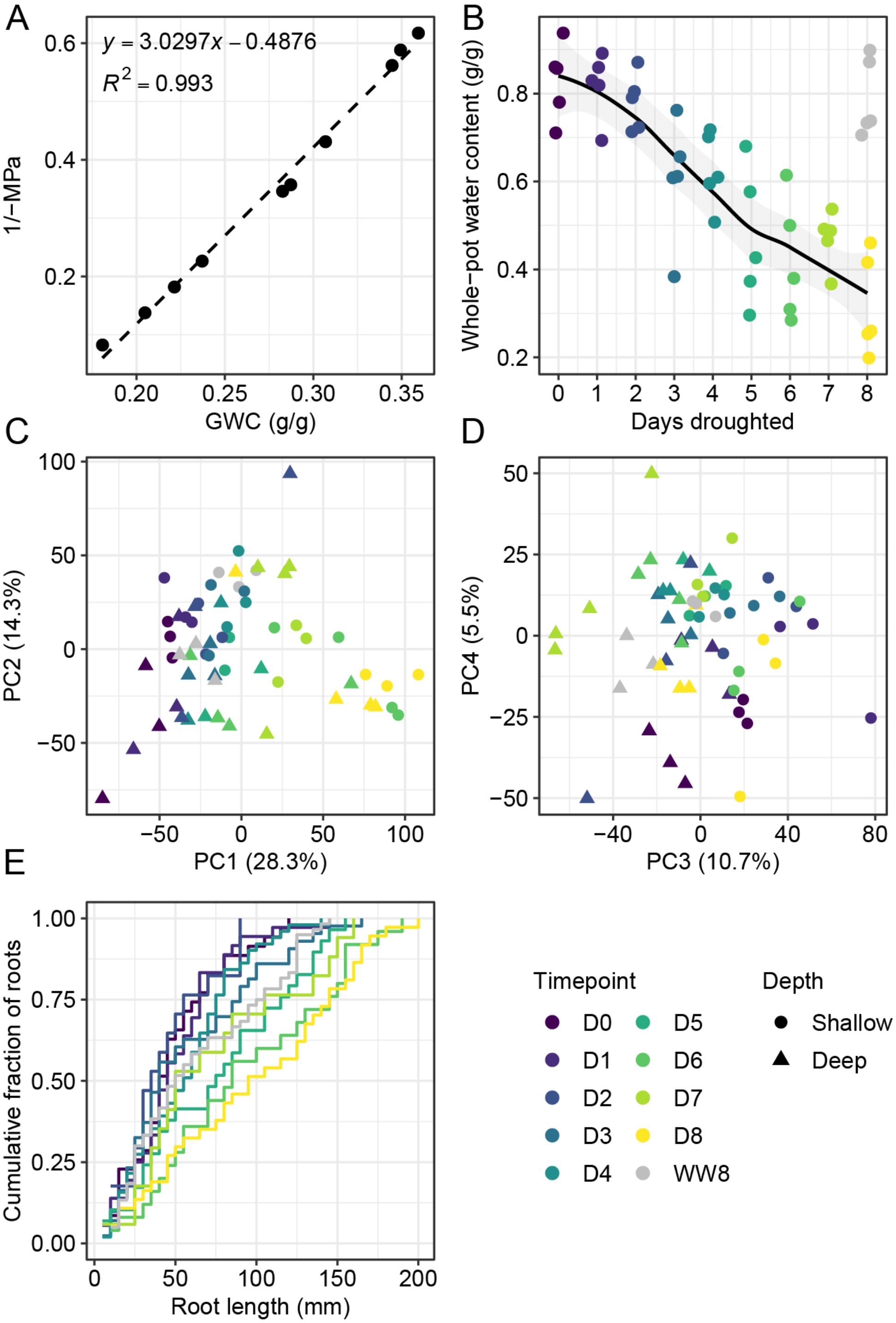



***SI Appendix* Fig. 1. Supplementary data supporting Figure 1.** (*A*). Moisture-to-water potential curve generated by METER Group, Inc. (Pullman, WA, USA) using a WP4C instrument and linear regression to establish a conversion from gravimetric water content (GWC) to water potential in MegaPascals (MPa) of the GreensGrade Profile substrate used to grow plants. (*B*) Whole pot water content over time in the water deficit experiment. (*C, D*) Principal component (PC) analysis of RNA-sequencing samples of the well watered and time course of water deprived root systems shows separation by stress and by sampling depth. (*E*) Cumulative fraction plot of root lengths showing a shift in root length distribution over the time course.

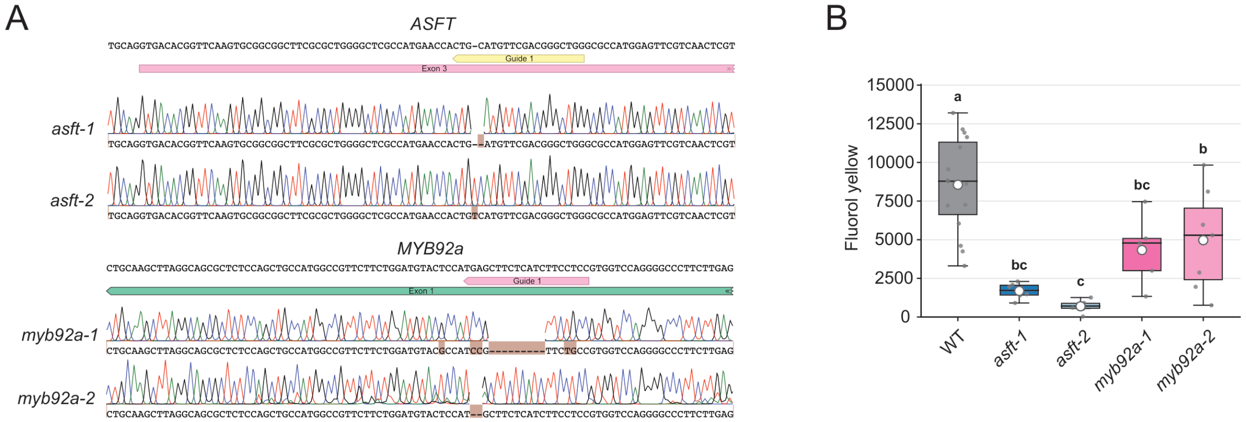


***SI Appendix* Fig. 2. Generation of mutants with CRISPR-Cas9 and phenotyping for reduction in suberin.** (*A*) Sanger sequencing of PCR-amplified genomic DNA of targeted region for *asft* and *myb92a* mutants generated using CRISPR-Cas9. *asft-1* has a 1 bp deletion and *asft-2* a 1 bp T insertion within exon 3, both leading to frameshift mutations with early stop codons. *myb92a-1* carries a 9 bp deletion and 4 bp substitution in the region encoding the MYB DNA binding domain, eliminating domain-defining residues. *myb92a-2* carries a 2 bp deletion causing a frameshift and early stop codon. (*B*) Rice plants grown on 0.5x MS media with 1% (w/v) sucrose for 2 d and then transferred to 0.5x MS media with 1% (w/v) sucrose additionally containing 1 μM ABA for 2 d. Suberin was stained with Fluorol Yellow (0.01% (w/v) in methanol) with Aniline Blue counterstaining and visualized using a Typhoon biomolecular imager. Fluorescence intensity was quantified using ImageJ. Significant differences were determined with ANOVA and Tukey’s HSD, with letters assigned by groups with $p < 0.05$.

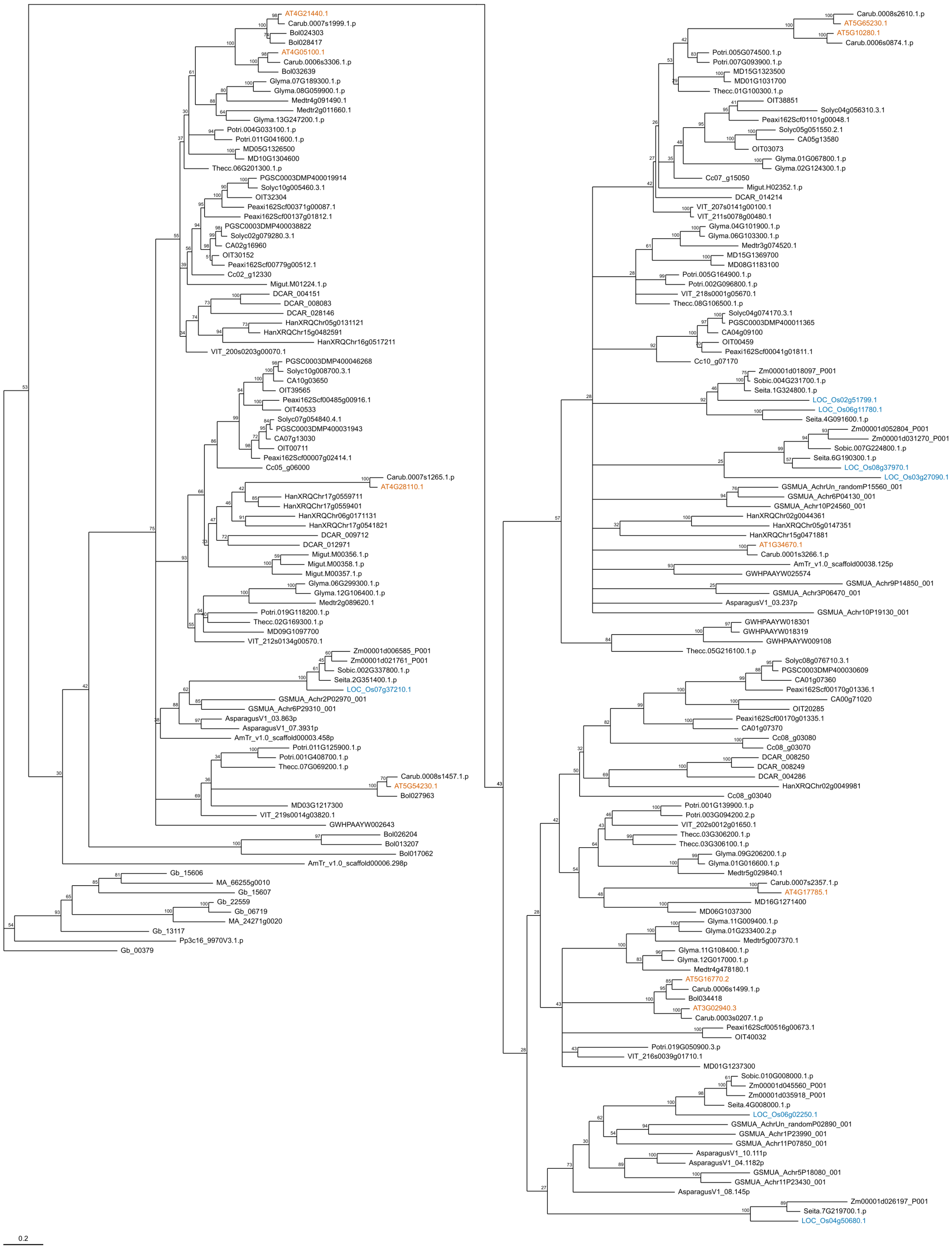


***SI Appendix* Fig. 3. Phylogeny of MYB proteins that regulate suberin across seed plants.** *Arabidopsis* gene IDs in orange; rice gene IDs in blue. Scale bars are amino acid substitutions per site. Branches below 25% bootstrap support are collapsed; otherwise, labeled. Species legend: AmTr: *Amborella trichopoda*, AT: *Arabidopsis thaliana*, Asparagus: *Asparagus officinalis*, Azfi: *Azolla filiculoides*, Bol: B*rassica oleracea*, Carub: *Capsella rubella*, CA: *Capsicum annuum*, Cc: *Coffea canephora*, Cp: *Cucurbita pepo*, DCAR: *Daucus carota*, Gb: *Ginkgo biloba*, Glyma: *Glycine max,* HanXRQ: *Helianthus annuus*, MD: *Malus domestica*, Mapoly: *Marchantia polymorpha*, Medtr: *Medicago truncatula*, Migut: *Mimulus guttatus*, GSMUA: *Musa acuminata*, OIT: *Nicotiana attenuata*, GWHPAAYW: *Nymphaea colorata*, LOC_Os: *Oryza sativa japonica*, Peaxi: *Petunia axillaris*, Pp: *Physcomitrella patens*, MA: *Picea abies*, Potri: *Populus trichocarpa*, Semoe: *Selaginella moellendorffii*, Seita: *Setaria italica*, Solyc: *Solanum lycopersicum*, PGSC: *Solanum tuberosum*, Sobic: *Sorghum bicolor*, Thecc: *Theobroma cacao*, VIT: *Vitis vinifera*, Zm: *Zea mays*.

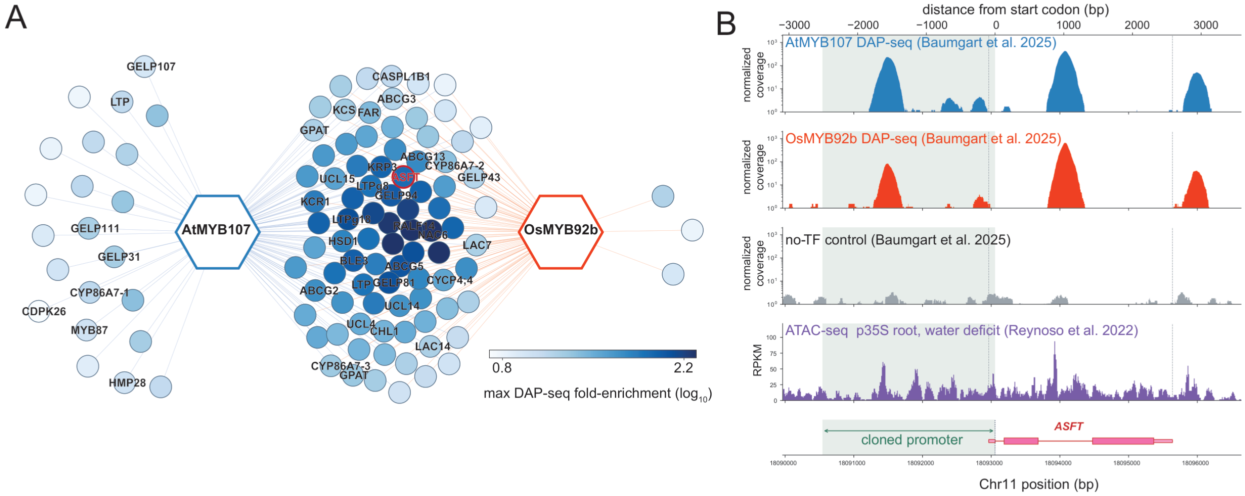


***SI Appendix* Fig. 4. Gene regulatory network prediction and *ASFT* promoter analysis from published DAP-seq data.** A. Predicted binding of a MYB39-clade transcription factor (AtMYB107) and a MYB92-clade transcription factor (OsMYB92b) from (23) in the -2000 to +500 promoter region of Suberin Coexpression module genes (blue circles) defined in (8). The *ASFT* gene’s circle is highlighted in red. B. Genome track views for DAP-seq and ATAC seq data from two studies for *ASFT*.

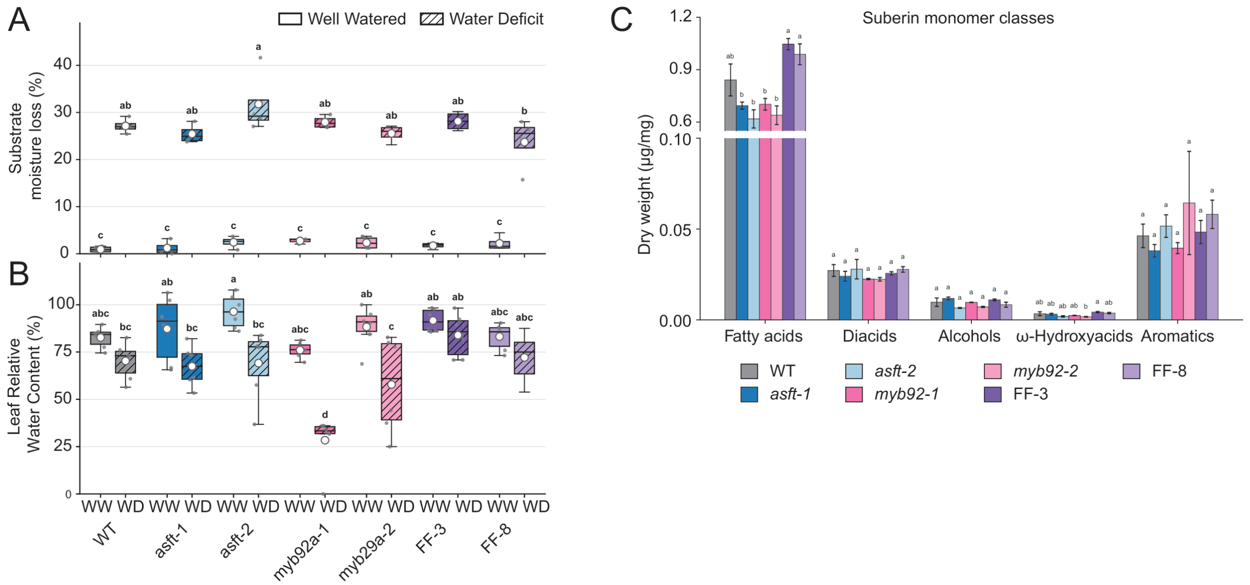


***SI Appendix* Fig. 5.** Soil moisture loss, leaf relative water content, and suberin metabolite levels across seven genotypes under well-watered (WW) and water-deficit (WD) conditions. **A.** Soil moisture loss (%) from D0 to 50% leaf rolling. **B.** Leaf relative water content in individual genotypes at end of stress. **C.** Metabolite class-level data. Suberin metabolite content summed for the five major suberin metabolite classes measured in whole root systems at the termination of the WD stress. Across all plots, letters indicate groups with significant differences ($p < 0.05$) from Tukey's HSD following ANOVA.

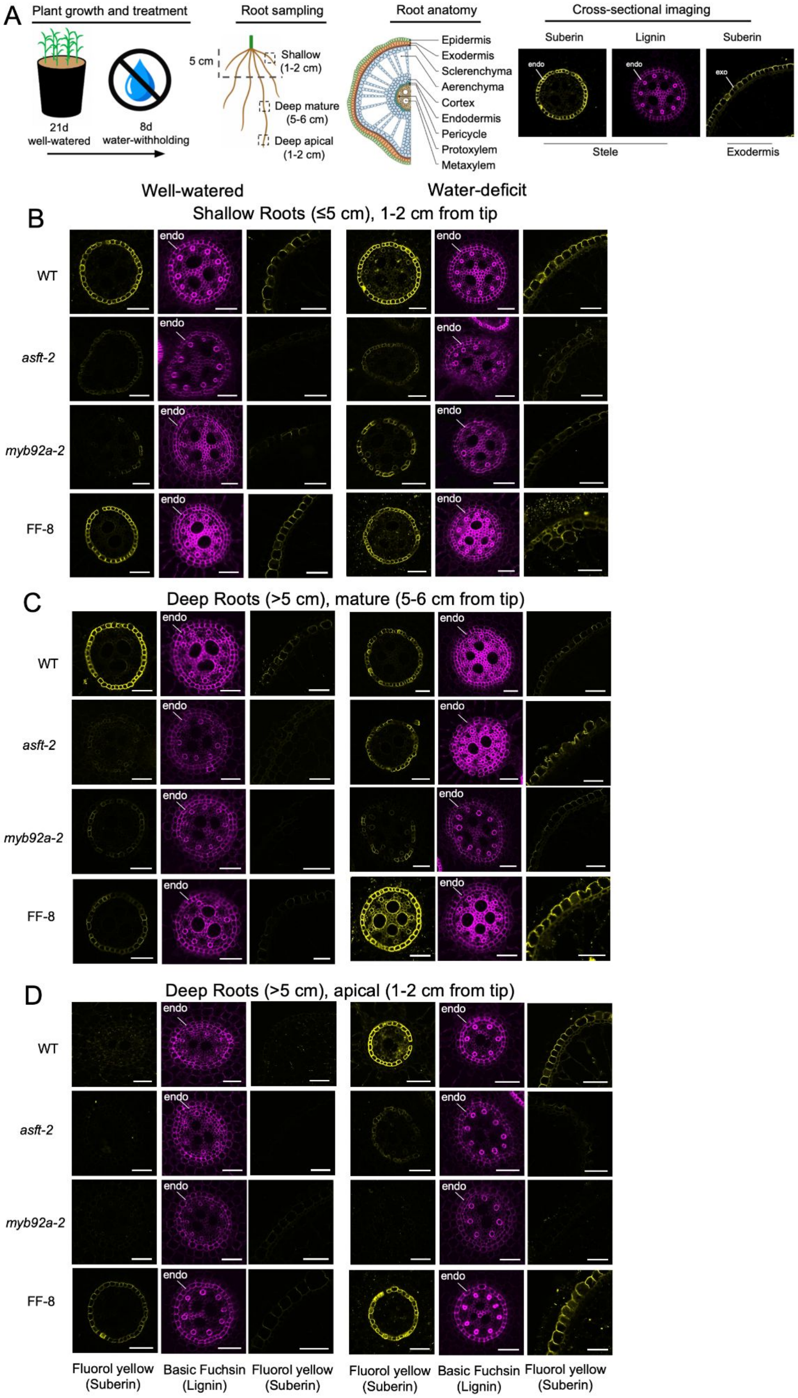



***SI Appendix* Fig. 6.** Root cross section imaging and quantification of suberin in the endo- and exodermis of *asft*, *myb92a*, and *pASFT:MYB92b* feedforward lines under well watered and water deficit conditions. Figure shows different lines than those used in Fig. 4. All images were taken with the same settings. **A.** Experimental design and sampling identical to Fig. 4. Sections were stained with Fluorol Yellow to visualize suberin and Basic Fuchsin to visualize lignin. **B.** Representative cross sections of shallow roots from WT, *asft-2*, *myb92a-2*, and *pASFT:MYB92b* feedforward (FF-3) genotypes under the two conditions. FY stain in yellow; BF in magenta. **C.** Representative images in mature region of deep roots (5-6 cm from tip). **D**. Representative images in apical region of deep roots (1-2 cm from the root tip).

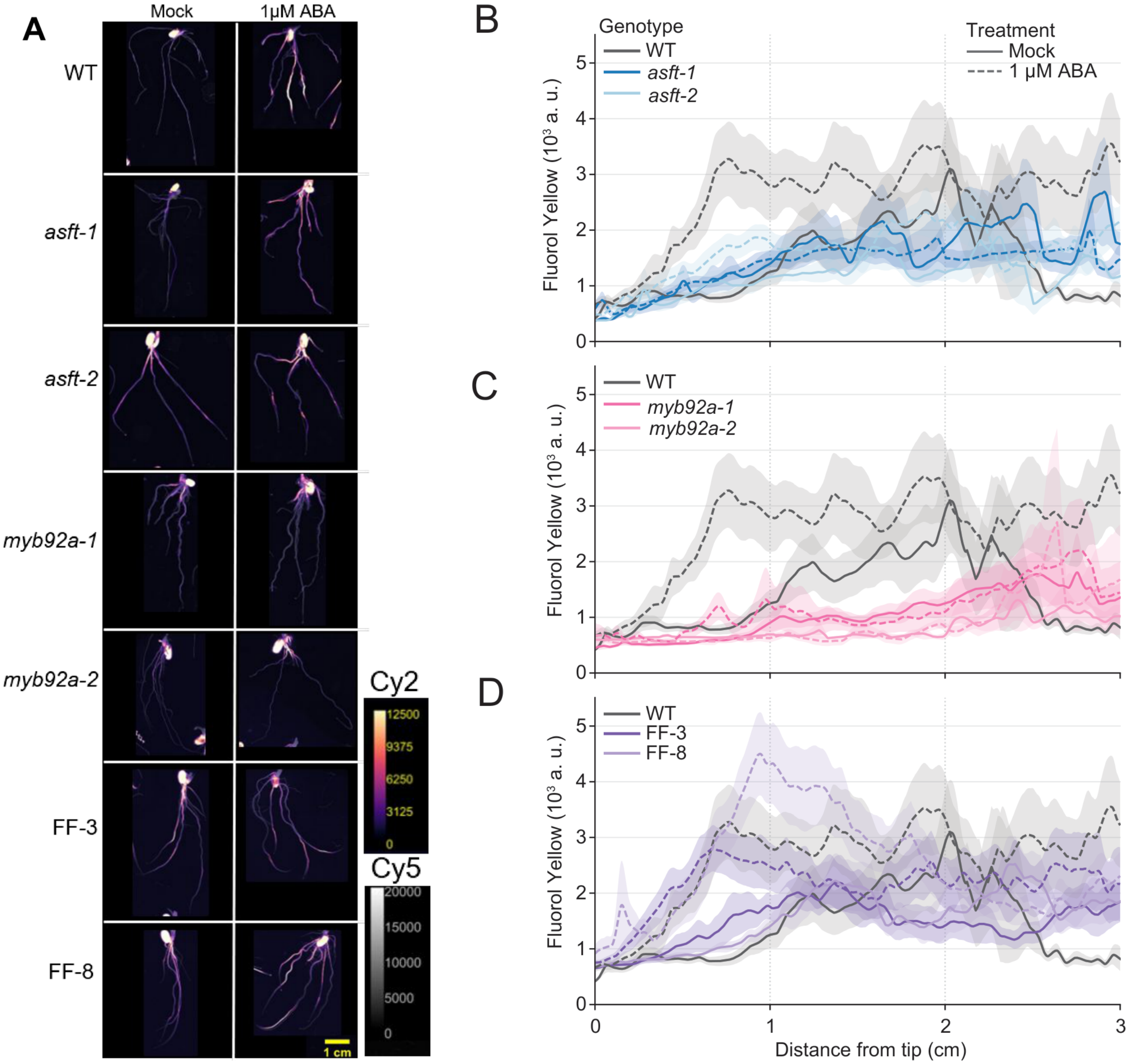


***SI Appendix* Fig. 7.** Crown root suberization response of ABA-treated seedlings (*A*) Representative images of 7-d old seedling root systems treated with or without 1 µM ABA for 24 h, stained with Fluorol Yellow (FY, Cy2 channel) and Aniline Blue (AB, Cy5) and imaged on the Typhoon. (*B*) Quantification of FY stain intensity as relative distance from root tip for WT, *asft-1, asft-2*, (*C*) WT, *myb92a-1*, *myb92a-2,* and (*D*) WT, FF-3, and FF-8.

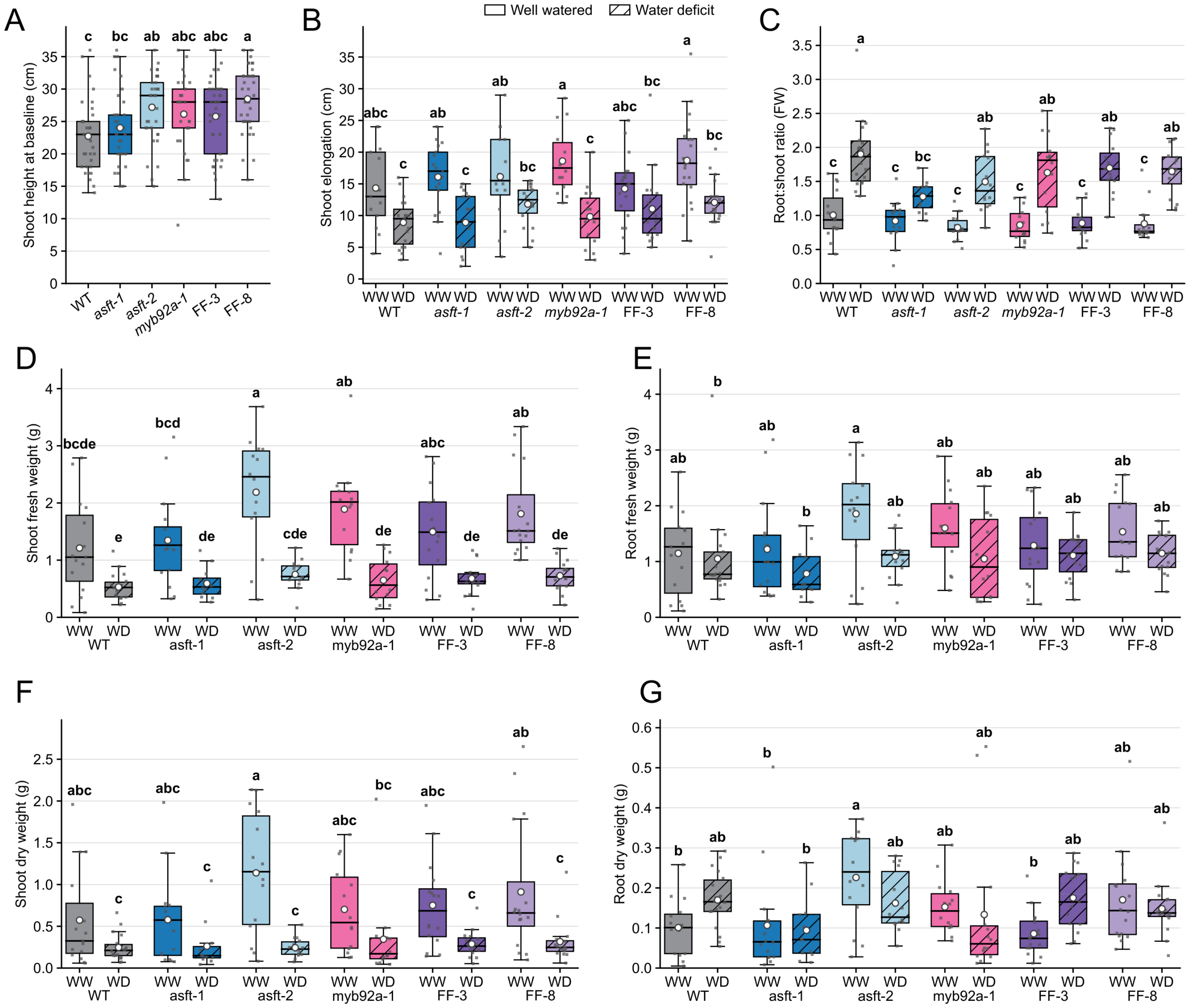


***SI Appendix* Fig. 8.** Growth measurements in greenhouse water deficit experiments. (*A*) Shoot height of 21-d old rice plants grown under well-watered conditions. (*B*) Shoot elongation under well-watered (WW) or water-deficit (WD) conditions. Plants were cultivated for 21 d then WW or WD for 13 d. (*C*) Root to shoot fresh weight ratio of plants measured in *B*. (*D*) Shoot fresh weight (*E*) Root fresh weight (*F*) Shoot dry weight (*G*) Root dry weight.
